# Mobile elements and accessory regions drive diversification of the clonal fungal plant pathogen *Colletotrichum lupini*

**DOI:** 10.64898/2026.12.19.774822

**Authors:** Joris A. Alkemade, Michael Schneider, Verena Simon-Kutscher, Ivan Skakov, András Patyi, Simona Crivelli, Samuel T. Horsfield, Michał Książkiewicz, Mariateresa Lazzaro, Daniel Croll

## Abstract

• How clonal fungal lineages generate genetic diversity and adapt to changing environments remains poorly understood. The lack of sexual reproduction should largely prevent the emergence of fitter genotypes. Here, we investigated how a highly successful lineage of the clonal fungal plant pathogen *Colletotrichum lupini*, which causes lupin (*Lupinus* sp.) anthracnose, underwent genomic diversification and gained virulence.

• We generated high-quality long-read genome assemblies for 18 isolates of the globally distributed lineage II to investigate structural and epigenomic variation. Despite strictly clonal propagation, isolates exhibited distinct virulence profiles on two white lupin (*L. albus*) cultivars.

• Extensive structural variation was associated with transposable elements (TEs), including cargo variation among three large *Starship* elements and a 382-kbp TE-rich accessory region containing putative virulence genes. Additional accessory regions were likely created by horizontal transfer of a *Starship*-like element, alongside a mitochondrial multigene mobile element. Recent gains in TE activity may have facilitated this genomic plasticity.

• Our findings demonstrate that even highly homogeneous clonal lineages can harbour unexpectedly extensive genomic diversity. Recent TE-driven structural variation and horizontal genetic transfer may contribute to the emergence of adaptive diversity, challenging the conventional view that clonal fungal lineages have limited evolutionary potential.

## Introduction

Several of the most important fungal crop pathogens, including members of the genera *Fusarium* (Fayyaz *et al*., 2023), *Verticillium* (Chen *et al*., 2021; Alkemade *et al*., 2025b), and *Colletotrichum* (Alkemade *et al*., 2026), strictly reproduce clonally. While sexual recombination generates genetic diversity in many fungal populations, clonal propagation enables the rapid spread of successful variants (McDonald & Linde, 2002). Indeed, many fungal species appear to have lost the capacity for sexual reproduction altogether and persist as strictly clonal lineages (Taylor *et al*., 2015). In the absence of frequent recombination, other sources of variability become increasingly important. Transposable element (TE)-rich accessory genomic regions and chromosomes (van Westerhoven *et al*., 2024a, 2025), large mobile elements known as *Starships* (Urquhart *et al*., 2023; Sato *et al*., 2025), and horizontal gene transfer (HGT; Barragan *et al*., 2024; Romeijn *et al*., 2025; Alkemade *et al*., 2026) have collectively been reported to generate genomic variation that can facilitate adaptation, host specialization, and the emergence of virulence. However, how these mechanisms shape diversification and aid adaptation within single clonal lineages remains poorly understood.

*Colletotrichum lupini*, the causal agent of lupin (*Lupinus* sp.) anthracnose, represents an extreme example of a clonal fungal pathogen. The species comprises at least four clonal lineages (I–IV), one of which has spread globally, whereas the remaining lineages are largely confined to the South American Andes (Alkemade *et al*., 2023). Genomic comparisons between lineages indicate that diversity is primarily driven by TE content, effector presence/absence, variation in accessory chromosome 11 (Alkemade *et al*., 2024) and mobile genetic elements (Menicucci *et al*., 2026). However, the species is characterized by extremely low genetic diversity within lineages, with individual isolates often being genetically indistinguishable. Nevertheless, isolates within the same lineage can exhibit distinct colony morphologies and virulence profiles (Alkemade *et al*., 2021b), suggesting that mechanisms beyond conventional nucleotide variation contribute to phenotypic diversification.

How *C. lupini* clones generate diversity is relevant because anthracnose disease remains one of the major constraints to lupin production (Alkemade *et al*., 2025a). As Europe seeks to increase domestic plant-based protein production, white lupin (*L. albus*) has emerged as a promising crop due to its high seed protein content (Gulisano *et al*., 2019), ability to mobilize soil phosphorus (Gallardo *et al*., 2020), and ecological benefits for native bee populations (Bishop *et al*., 2025). Although breeding efforts are focusing on developing cultivars with improved tolerance to anthracnose (Alkemade *et al*., 2022; Schwertfirm *et al*., 2024), the adaptive capabilities of *C. lupini* remain insufficiently understood.

To investigate the genomic basis of variation in a strictly clonal pathogen, we surveyed *C. lupini* populations across Germany and Switzerland. We combined virulence phenotyping on susceptible and tolerant white lupin cultivars with high-quality long-read genome sequencing to identify structural and accessory genomic variation among clonal isolates. We aim to show how clonal lineages evolve and which mechanisms are involved. By identifying the mechanisms that generate diversity in an otherwise genetically uniform pathogen, this study provides broader insight into how clonal fungal pathogens adapt in the absence of sexual recombination and how this may influence the durability of resistance deployed against *C. lupini*, thereby informing future breeding strategies.

## Materials and Methods

### Culture collection

Nineteen *Colletotrichum lupini* isolates were collected across Germany and Switzerland between 2021 and 2025. The isolates were single-spored and maintained on potato dextrose agar (PDA; Carl Roth, Germany) at 22 °C in the dark as working cultures. For long-term storage, isolates were kept in 25% glycerol at −80 °C. Together with isolates from the FiBL culture collection and the Julius Kühn Institute in Germany, this resulted in a total of 27 isolates, of which 24 were used for virulence assays and 18 were prepared for DNA extraction and sequencing (**Table S1**).

### Virulence assays and statistical analysis

Virulence assays were performed as described previously (Alkemade *et al*., 2021a) on the tolerant Frieda and susceptible Amiga white lupin (*L. albus*) cultivars. We used a randomized block design, with 12 replicates per isolate divided over two experiments under controlled conditions (16-h light, 22 °C). Two-week-old seedlings were inoculated and disease scores (1–9) were recorded at 0, 4, 7 and 14 days post-inoculation (dpi) to calculate the standardized area under the disease progress curve (sAUDPC; Jeger & Viljanen-Rollinson, 2001). Lesion size (LS; mm) and stem length were measured at 14 dpi.

Statistical analyses were performed with R using the packages *lme4* (Bates *et al*., 2015), *lmerTest* (Kuznetsova *et al*., 2017), *emmeans* (Lenth *et al*., 2020), *stats* and *multcomp* (Hothorn *et al*., 2012). Virulence data were analysed separately for each lupin cultivar using linear mixed-effects models (LMMs), with isolate included as a fixed effect and replicate nested within block, which was in turn nested within experiment, included as random effects. Models were fitted using restricted maximum likelihood (REML). Where necessary, response variables were square-root transformed or, for percentage data, logit-transformed to improve compliance with the assumptions of residual normality and homogeneity of variance. Estimated marginal means (EMMs) were calculated for each isolate using the *emmeans* package. Effect contrasts were subsequently performed to compare the estimated marginal mean of each isolate with the overall mean across isolates. P-values were adjusted for multiple comparisons using the multivariate testing (MVT) method.

### DNA extraction, sequencing and genome assembly

For DNA extraction, 10-day-old mycelium was frozen at −80 °C, lyophilized for 24 h, and homogenized using a TissueLyser II (QIAGEN, Hilden, Germany) at 30 Hz for 40 s. Samples were incubated in 800 µL extraction buffer (1 M Tris, 4 M NaCl, 10% SDS, 0.5 M Na EDTA, pH 8.0) at 65 °C for 10 min, followed by RNase A treatment (5 µL; Macherey-Nagel) at 37 °C for 20 min. After adding 300 µL potassium acetate (5 M), samples were centrifuged at 3400 rcf for 10 min. DNA was precipitated from the supernatant with 400 µL isopropanol, centrifuged at maximum speed for 10 min, washed twice with 600 µL 70% ethanol, air-dried for 15 min, and resuspended in 55 µL ddH O. An additional RNase A treatment (37 °C, 1 h) was followed by a two-step AMPure XP bead cleanup (Beckman Coulter), using sequential high and low bead-to-DNA ratios to remove shorter fragments and enrich for high-molecular-weight DNA.

Sequencing was performed with Oxford Nanopore Technologies (ONT; Oxford, UK). Libraries were prepared using the Native Barcoding Kit 96 V14 (SQK-NBD114.96). A starting amount of 250 ng DNA was used for all 18 samples; the remaining steps were performed according to the manufacturer’s instructions. We loaded 50 fmol of the final pooled library onto R10.4.1 flow cells (FLO-PRO114M) and sequenced for 24 hours on a PromethION 2, followed by a flow cell wash and reloading with 50 fmol for a further 72 hours of sequencing. Base calling and barcode identification were performed with Dorado v7.11.2 using the super-accurate base calling algorithm and retaining all reads with a quality above 12. Read quality was evaluated using FastQC v0.11.9 (Andrews, 2010) and summarized using MultiQC v1.14 (Ewels *et al*., 2016). Raw ONT reads were filtered for a length of > 500 bp and an average Phred quality of > 12 using Chopper v0.8.0 (De Coster & Rademakers, 2023). Genomes were assembled with Flye (Kolmogorov *et al*., 2019), polished with raw ONT reads using Racon (v1.5.0; Vaser *et al*., 2017) and with Illumina reads (when available) using two rounds of Pilon (v1.23; Walker *et al*., 2014).

For comparative genome analysis, we included 12 publicly available *C. lupini* and 17 *C. acutatum* species complex (CaSC) genome assemblies (**Table S1**). QUAST v5.0.2 (Gurevich *et al*., 2013) was used to assess assembly quality, and genome completeness was estimated based on the presence of conserved single-copy genes using BUSCO v6.0.0 (Manni *et al*., 2021) with the *glomerellales_odb10* database. Assemblies were classified as long (N50 > 2 Mb, < 15 contigs) or short assemblies for downstream analysis.

### Transcriptomics and methylation analysis

Transcriptome analysis was performed using *C. lupini* isolate Clup04 (JA01; **Tables S1** and **S2**) during infection of two contrasting *Lupinus albus* genotypes, the susceptible cultivar Start and the more tolerant breeding line B23_21 (Książkiewicz *et al*., 2024). Two-week-old seedlings were spray-inoculated (10^5^ spores/ml). Leaf samples were collected at 1, 12, 24, and 48 hours post-inoculation (hpi), with five biological replicates per condition. Samples were homogenized with a a TissueLyser II and RNA was extracted using a Maxwell RSC Plant RNA Kit (Promega, Mannheim, Germany) using a Maxwell RSC 48 automated extraction system. RNA was sequenced by Novogene on an Illumina NovaSeq X Plus Series platform (150-bp paired-end reads). Reads not mapping to the white lupin reference genome were aligned to the Clup04 genome using STAR v2.7.10a (Dobin *et al*., 2013). The same procedure was applied to previously published transcriptomic data (Dubrulle *et al*., 2020), using Clup02 as the reference genome. Gene and transposable element (TE) counts, including LINE, LTR, SINE, and DNA transposons, were obtained using HTSeq-count v2.0.5 (Anders *et al*., 2015), with a minimum mapping quality of 20 and excluding multimapping reads. Read counts were normalized, and differentially expressed genes (DEGs) were identified using DESeq2 with a Bonferroni-corrected significance threshold (Love *et al*., 2014).

### Phylogenetics and population structure

The phylogenetic relationships among the 50 isolates (**Table S1**) were inferred from 6,841 conserved single-copy BUSCO genes with 1,000 bootstrap replicates using IQ-TREE v2.2.5 (LG+F+G4; Minh *et al*., 2020) within the BUSCO phylogenomic pipeline, available at https://github.com/jamiemcg/BUSCO_phylogenomics. Phylogenetic tree figures were rendered with iTOL. For individual protein trees, sequences were aligned using MAFFT (L-INS-i) and trimmed with trimAl (-gt 0.5; Capella-Gutiérrez *et al*., 2009). Maximum-likelihood phylogenies were inferred from the concatenated alignments using IQ-TREE with ModelFinder (1,000 UFBoot, 1,000 SH-aLRT replicates; (Kalyaanamoorthy *et al*., 2017; Hoang *et al*., 2018).

Variants were called by mapping assemblies to reference genome Clup02 using BWA v0.7.17 (Li, 2013). Resulting SAM files were converted to BAM files, which were sorted and indexed using SAMtools v1.16.1 (Danecek *et al*., 2021). Variant calling was performed using BCFtools v1.14 mpileup, and variants were filtered for quality (Q20), minor allele count (2), minor allele frequency (0.05), and missing data (0.95), retaining only biallelic SNPs, using VCFtools v0.1.16 (Auton & Marcketta, 2009). Population structure was analysed using principal component analysis (PCA; prcomp in R 4.5.1 (R Core Team, 2020) and admixture analysis with ADMIXTURE v1.3.0 (Alexander *et al*., 2009) using ten independent runs (K) with ten-fold cross-validation.

### Genome annotation

Transposable elements (TEs) were annotated and soft-masked with the Earl Grey pipeline (Baril *et al*., 2024), using the clustered MycoMobilome v1.1 database (Baril & Croll, 2026), removing putative spurious TE annotations (< 100 bp) and running HELIANO v1.3.1 for Helitron-like element detection (Li *et al*., 2024). TE divergence landscapes were assessed by extracting mean Kimura 2-Parameter (K2P) distances from Earl Grey output. For comparative TE analysis among C. lupini long-read assemblies, the EarlGrey Pangenome Pipeline (ParTEA v0.2.2 Baril *et al*., 2026) was used. *Starship* elements were identified for assemblies with an N50 > 0.75 Mb using Starfish v0.3.3 (Gluck-Thaler & Vogan, 2024) with default parameters. Candidate *Starship*s were identified based on sequence similarity to curated reference elements and the presence of hallmark tyrosine recombinase (YR) ‘captain’ genes, using BLAST v2.12.0+ (Camacho *et al*., 2009). To reduce false positives, predicted elements were further validated through synteny analysis with closely related species using *nucmer* from MUMmer v4.0.0 (Marçais *et al*., 2018), requiring alignments of ≥10 kbp with >80% nucleotide identity.

Gene annotation was performed with Funannotate v1.8.17 (Palmer & Stajich, 2020), using transcripts of *C. lupini* Clup02 and UniProt proteins, and CDS transcripts from NCBI reference genomes of *C. abscissum, C. fioriniae, C. fructicola, C. kahawae, C. orchidophilum, C. scovillei, C. nymphaeae and C. lupini* as evidence. Augustus v3.5.0 (Keller *et al*., 2011) was pretrained on Clup02 (Baroncelli *et al*., 2021). Predicted proteomes were assessed for completeness using BUSCO in protein mode (*glomerellales_odb10)*. The secretome was defined as proteins with a signal peptide but no transmembrane domain as predicted by SignalP v6.0 (Teufel *et al*., 2022) followed by TMHMM v2.0 (Krogh *et al*., 2001). Secreted proteins were screened for effector candidates by EffectorP 3.0 (Sperschneider & Dodds, 2022). Functional annotation was performed with the “annotate” pipeline of Funannotate, integrated with InterProScan v5.78-109.0 (Jones *et al*., 2014), antiSMASH v8.0.4 (Blin *et al*., 2025) and SignalP.

### TE content evolutionary dynamics

To identify shifts in TE content that deviate from phylogenetic expectations across the CaSC phylogeny, we used the Ornstein–Uhlenbeck shift model (OUshifts Bastide *et al*., 2018) implemented in the R package phylolm (Ho & Ané, 2014). We applied the model to TE content data and the corresponding pruned phylogeny, allowing a maximum of 10 shifts and using the modified Bayesian Information Criterion (mBIC) to select the best-supported shift configuration.

### Methylation association analysis

Nanopore reads with DNA methylation (5mC and 5hmC) calls were aligned to the *C. lupini* Clup04 reference genome using Dorado (v1.2.0) and sorted with SAMtools. Methylation levels were quantified using modkit (v0.6.4) and aggregated across genes, flanking regions, *Starship* elements, and transposable elements using a custom Julia script. Differentially methylated regions (DMRs) were identified using a minimum coverage of 20 reads and |Cohen’s h| > 0.5. Associations between regional methylation levels and virulence (eAUDPC, estimated marginal means) across 14 isolates were initially assessed using a genome-wide association study (GWAS)-like approach in rrBLUP (v4.6.2), accounting for population structure with five principal components. Subsequently, ridge-regression Best Linear Unbiased Prediction (BLUP) models were fitted using 72,843 variable methylation markers. Predictive performance was evaluated by fivefold cross-validation using Pearson’s correlation (*r*) and root mean square error (RMSE). Markers were progressively selected based on absolute effect sizes across three layers (100%, 1%, and 5% of the preceding layer), with feature selection performed within training folds to prevent data leakage. Markers consistently selected across all folds were evaluated as a consensus panel against randomly selected markers. Candidate loci were further investigated using BLAST homology searches.

### Pangenome analysis

Core and accessory regions (Ars) were identified in *C. lupini* by performing all-vs-all whole-genome alignments with nucmer (max-match), as described previously (van Westerhoven *et al*., 2024a). We removed small alignments with delta-filter (-l 5,000) and only retained the best match per alignment (-1). Genomic regions present in all 30 *C. lupini* isolates were considered core, regions present in < 85% of isolates were considered accessory, and regions between these values were considered softcore. Pairwise similarities between accessory regions (ARs) and alignments were visualized with Circlize (Gu *et al*., 2014), GenoPlotR (Guy *et al*., 2010) and gggenomes (Hackl *et al*., 2024) in R.

To detect groups of homologous chromosomes within *C. lupini*, long-read assemblies were used to map all contigs to each other using wfmash v0.10.3 (Marco-Sola *et al*., 2021) within PanGenome Graph Builder (PGGB; Garrison *et al*., 2024). To determine the optimal settings, we tested different values for the length of mapped segments (-s, 2.5, 5, and 10 kbp) and the block length of the chained segments (-l, 5, 10, 25, 50, and 100 kbp). The resulting all-vs-all homology mappings between chromosomes were used to construct a chromosome network (*paf2net.py*). Chromosome communities were detected in the all-vs-all homology mappings using the Leiden algorithm (Traag *et al*., 2019). Community statistics were determined and visualized using the igraph Python module v1.0 (Antonov *et al*., 2026).

Orthologous groups (OGs) were identified with OrthoFinder v2.3.8 (Emms & Kelly, 2019). OGs present in all isolates were considered core, OGs found in > 85% of the genomes were considered softcore, and OGs found in < 85% of the genomes were considered accessory.

### Mitogenome analysis

For the mitochondrial analysis, we assembled 158 mitogenomes from 22 members of the CaSC (**Table S3**). Illumina reads were assembled with GetOrganelle v1.7.7.0 (-F fungus_mt -R 10 -k 21,45,65,85,105; Jin *et al*., 2020), seeded with the *cox1* CDS of the closest published mitogenome in the nuclear phylogeny. Failed assemblies were repeated with the whole mitogenome of the closest isolate as seed (-R 30). Long reads were filtered by mapping to the closest published mitogenome with minimap2 v2.26 (Li, 2018) and assembled with Canu v2.2 (Koren *et al*., 2017). ONT reads were also assembled with an automated NanoMito recipe (github.com/Saskia-Oosterbroek/NanoMito), using NanoFilt (De Coster & Rademakers, 2023) and Flye v2.9.2. Only circular mitochondrial assemblies were retained. Genomes were rotated to the *cox1* start and ORFs were annotated with MFannot (Lang *et al*., 2023). Protein domains were assigned with hmmsearch within HMMER v3.3.2 (Eddy, 2011) against Pfam-A v35.0 (Mistry *et al*., 2021) and were characterized with InterProScan.

Following mitogenome collection and assembly, phylogenies were inferred from MAFFT alignments of 14 core ORFs trimmed with trimAl (-gt 0.5) using IQ-TREE with ModelFinder (1,000 UFBoot, 1,000 SH-aLRT replicates). Mitochondrial genome variation was then examined using blastn to identify accessory regions. These regions and their ORFs were screened against the assembled *Colletotrichum* mitogenomes, annotated proteins, nuclear sequences and NCBI databases using blastn, tblastn and blastp (E ≤ 1e-5). Sequence presence was defined by ≥ 90% coverage and identity, and identical sequences were grouped into haplotypes. Protein phylogenies were reconstructed using homologs from *Colletotrichum* and the NCBI database. Finally, genomic synteny was assessed using BLAST and visualized with genoPlotR.

## Results

### European isolates all belong to one clonal lineage

To investigate the mechanisms driving genomic diversification within the presumably clonal *C. lupini* population in Europe, 19 isolates were collected between 2021 and 2025 in Switzerland (13) and Germany (6; **Table S1**). Eleven of these isolates, joined by seven isolates from South America, Australia and Europe representing the four described clonal lineages (I–IV) of *C. lupini*, were sequenced using ONT (**Table S1**). This resulted in high-quality genome assemblies (N50 > 6.6 Mb, BUSCO > 98%) and single-contig mitochondrial assemblies for all sequenced isolates. The resulting genome assemblies were supplemented by available long- and short-read assemblies of *C. lupini* and related members of the *C. acutatum* species complex (CaSC), resulting in a total of 30 *C. lupini* and 20 *CaSC* genome assemblies (**Table S1**). Given their relatively small size, mitochondrial genome assemblies were supplemented with assemblies from all available genomic resources for the CaSC (**Table S3**). Phylogenetic analysis based on 6,841 conserved single-copy BUSCO genes (**Fig. 1a**), together with population structure analysis within *C. lupini* based on 17,064 biallelic SNPs (**Fig. S1**), confirmed the previously described four clonal lineages and showed that all German and Swiss isolates collected in this study belong to clonal lineage II.

**Figure 1.**
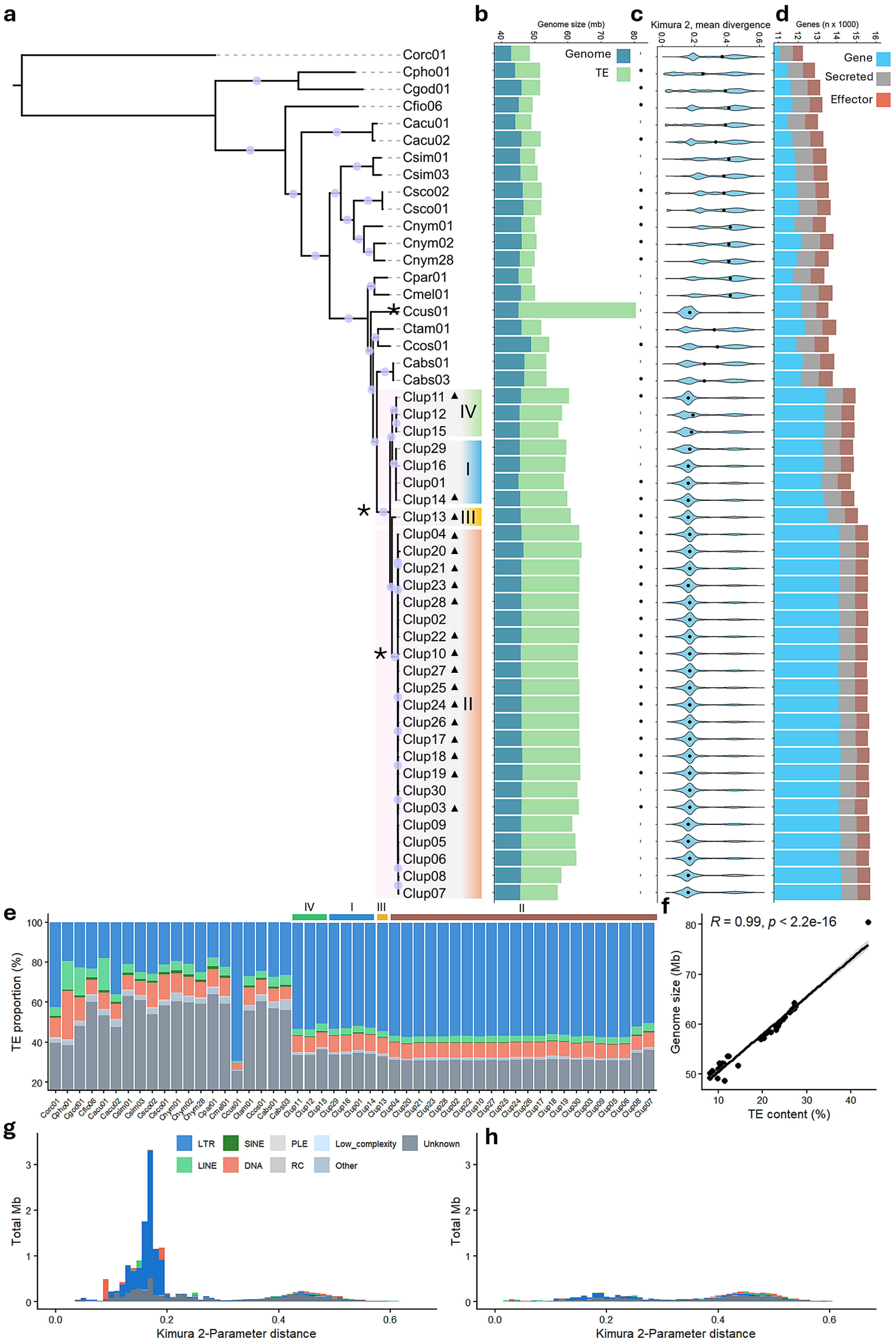
Genetic diversity of *Colletotrichum lupini.* **(a)** Phylogenomic tree based on 6,841concatenated conserved single-copy BUSCO genes estimated by maximum likelihood with 1,000 bootstrap replicates. Blue dots on nodes indicate bootstrap values above 90. Coloured areas with Roman numerals (I–IV) indicate clonal lineages. Asterisks (*) indicate large OU shifts in TE content. Triangles (Δ) following isolate codes indicate samples sequenced in this study. **(b)** Genome size (blue) with transposable element (TE) content (green) in Mbp. Dots (●) indicate long-read and dashes (-) short-read assemblies. **(c)** Mean TE divergence (Kimura 2-parameter (K2P) distance). **(d)** Number of predicted genes (×1,000). Blue indicates non-secreted, light red secreted, and dark red effectors. **(e)** Proportion of TE subclasses across all genomes with 100% referring to the total TE content of the respective genomes. **(f)** Correlation (Pearson) of TE content (%) with genome size. **(g)** TE divergence landscapes across *C. lupini* genomes and **(h)** *C. acutatum* species complex genomes, with the y-axis showing genomic proportion (Mb) occupied by each TE class and the x-axis indicating K2P distance. Peaks represent bursts of TE expansion, where younger elements (<0.2) indicate recent activity while older elements (>0.2) reflect ancestral bursts.

### Recent LTR transposon bursts drove *C. lupini* speciation and genome expansion

The genome of *C. lupini* is larger than those of most other CaSC species (61.8 vs. 52.4 Mb; 51 Mb when excluding *C. cuscutae*) and encodes more predicted genes (15,416 vs. 13,431), while effector counts are similar (675 vs. 652; **Fig. 1b, c**). When excluding TEs, genome sizes are nearly identical (45.8 vs. 45.9 Mb) and TE content strongly correlates with genome size (**Fig. 1f**; R = 0.99, p = 2.2 × 10⁻¹ ), indicating that TE content drives genome expansion in *C. lupini*. Consistent with this pattern, Ornstein–Uhlenbeck (OU) evolutionary shift analysis revealed a pronounced positive shift in the evolutionary optimum of TE content on the branch leading to *C. lupini* (+12.68), followed by a further shift within lineage II (+3.14; **Fig. 1b** and **S2**). These results suggest that changes in TE content in *C. lupini* deviate from the evolutionary pattern observed in related species, driven by species- and lineage-specific increases in TE content.

The inflated *C. lupini* genomes can largely be explained by more recent TE bursts (median K2P divergence distance = 0.17; **Fig. 1c**), compared to other CaSC species (K2P = 0.37), mainly attributable to long terminal repeat (LTR) retrotransposons (55%) and DNA transposons (7.5%; **Fig. 1e** & **g**). The large genome of *C. cuscutae* is also a result of a relatively recent TE burst (K2P = 0.17) of LTR transposons (69.5%; **Fig. 1c** and **S3**), indicating that LTRs drive genome expansion within the CaSC clade 1. Within lineage II of *C. lupini*, no clear differences in TE content (**Fig. 1b**) or K2P dynamics (**Fig. S4**) between isolates were found, and slight differences in TE content are most likely explained by discrepancies between short-read and long-read assemblies.

### Clones show diverse virulence patterns and overcome white lupin tolerance

Despite lineage II isolates being genetically indistinguishable based on SNPs and conserved genes (**Fig. 1a** and **S1**), virulence assays revealed clear phenotypic variability among isolates (**Fig. S5**). This variability was observed on both the tolerant white lupin cultivar Frieda (sAUDPC = 3.6; LS = 5.8 mm) and susceptible Amiga (sAUDPC = 4.5; LS = 10.8 mm), with a significant isolate effect for both cultivars and disease assessment methods (ANOVA, *p* < 0.001). On Amiga, all isolates showed clear disease symptoms, with Swiss isolate Clup22 being the most virulent (sAUDPC = 5.4, LS = 19.8 mm) and German isolate Clup26 the least (sAUDPC = 3.9, LS = 5.3 mm; **Fig. S5**). On Frieda, the Swiss isolate Clup25 (sAUDPC = 4.4, LS = 13.3 mm) and Chilean isolate Clup10 (sAUDPC = 4.5, LS = 13.8 mm) were highly virulent (*p* < 0.01; **Fig. S5**), whereas the reference isolate Clup02 showed average disease symptoms (sAUDPC = 3.8, LS = 4.5 mm), and Clup26 was only weakly virulent (sAUDPC = 2.7, LS = 1.5 mm, *p* < 0.01).

### TE derepression and role in virulence

To explain the observed virulence differences, we first examined unique and shared TE families across the long-read genome assemblies. This showed that most TE families are shared across *C. lupini*, with less than 1% being accessory but making up 4.5% of total TE content (**Fig. S6a**). Due to the overrepresentation of lineage II, only lineages I, III and IV showed the presence of unique TE families. Clustering isolates based on presence/absence of accessory TE families clearly separated the clonal lineages, but not isolates within lineages (**Fig. S6b, c**). However, the Swiss isolates Clup18 and 19 consistently grouped together and showed higher counts of LINE-L1 (MYCMOB1.1_FAMILY-2359-COLABS_DA), which is absent in lineage I.

TEs of Clup04 were expressed upon white lupin colonization, with the most highly expressed TE being a DNA transposon (MYCMOB1.1_FAMILY-140093-FUSOXY_PE; **Fig. S7d**) adjacent to a conserved actin-like protein 3 gene. Three LTR-Ty3 elements were also highly expressed, located within genes encoding an aldehyde dehydrogenase (chromosome 1), a WSC domain-containing protein (chromosome 4), and a major facilitator superfamily transporter (chromosome 7). Another highly expressed element, the DNA-TcMar-Fot1 transposon MYCMOB1.1_FAMILY-50130-UMBPUS_PE_7162, was located on chromosome 4 and absent from lineage I isolates. Overall, LTR retrotransposons were among the most highly expressed TE classes (**Fig. S7a**), consistent with previous findings (Alkemade *et al*., 2024), suggesting that TE activation during infection may reflect host-induced stress and potentially contribute to virulence.

### Accessory region on Chr 4 absent in Chilean resistance-breaking isolate

Accessory regions (ARs), which are present in some but not all isolates, are considered sources of diversity in fungal genomes. We performed all-vs-all whole-genome alignments to identify ARs (present in < 85% of isolates) in *C. lupini.* High synteny was observed within and between clonal lineages (**Fig. S8**), but approximately 18% of the *C. lupini* genome is considered accessory (**Fig. 2a**). When comparing the nucleotide similarity of ARs, *C. lupini* clearly splits by clonal lineage, with almost no ARs shared between lineages (**Fig. 2b**). Within lineage II, Swiss isolates Clup18 and 19 cluster together, indicating highly similar ARs. The ARs can be differentiated from core and softcore regions, having higher TE density, lower gene density and lower GC content (**Fig. 2c**). Plotting ARs on the reference genome Clup02 (**Fig. 2d**) reveals distinct AR compartments, confirms the previously described TE-rich accessory chromosome (AC) 11 (Alkemade *et al*., 2024) and highlights a large AR (382 kbp) on chromosome 4. This AR is unique to lineage II but absent from the resistance-breaking lineage II isolate Clup10 (**Fig. 2e**). The region contains stress-related genes (**Table S4**), including two predicted cytochrome P450 genes (Clup02_006945, 006946), a major facilitator superfamily (MFS) transporter (Clup02_006947), and three highly expressed genes encoding a necrosis-inducing protein (NPP1; Clup02_006943), a cyclic phosphodiesterase (Clup02_006942) and a NUDIX hydrolase (Clup02_006941; **Fig. S9**), which might be involved in pathogenicity.

**Figure 2.**
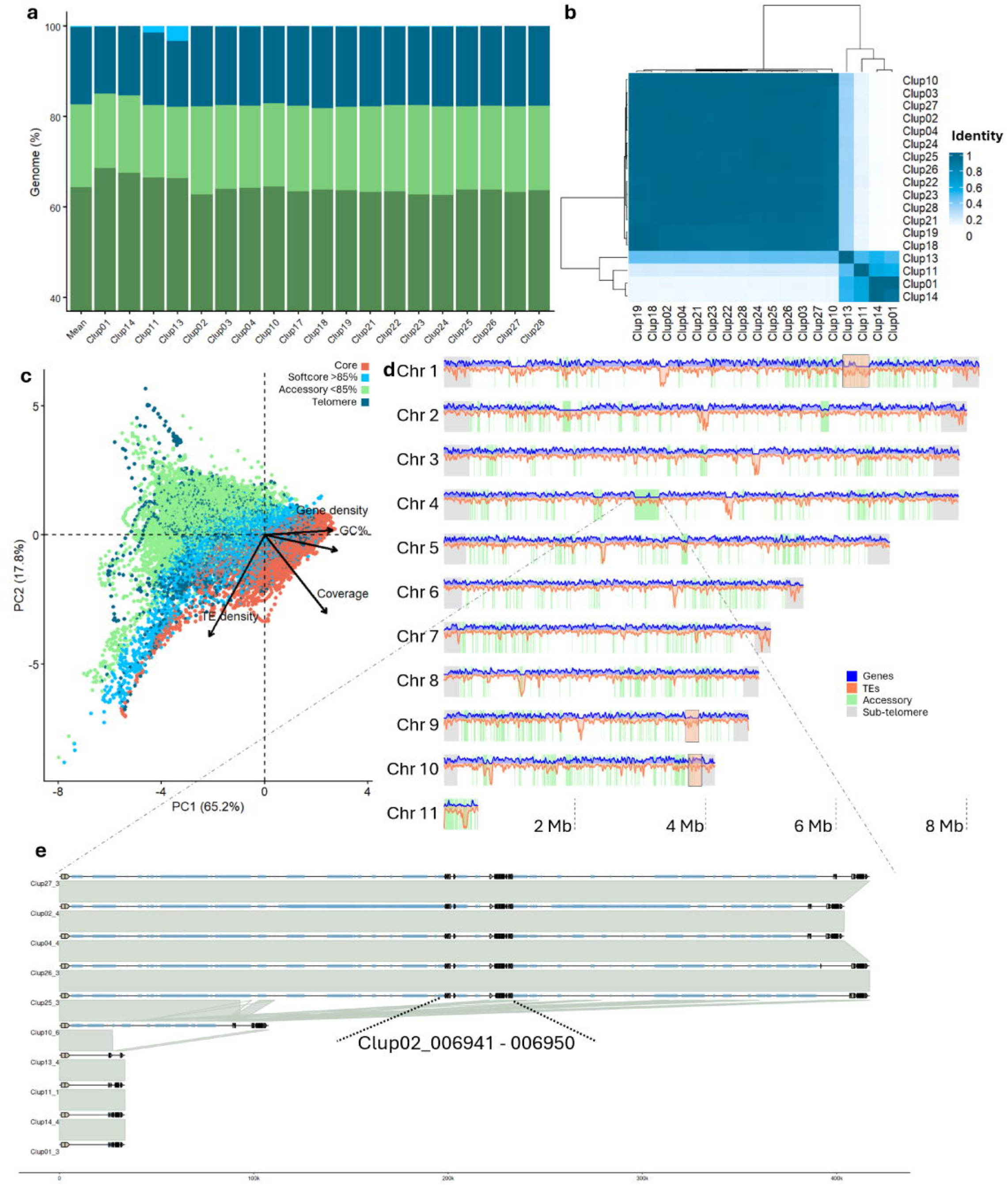
Accessory regions (ARs) of *Colletotrichum lupini* and Clup02. **(a)** Proportion of each genome allocated to core (present in all), softcore (present in > 85%), accessory (present in <85%) and unique regions. **(b)** Clonal *C. lupini* lineages strongly group together based on AR identity. ARs are highly lineage-specific, sharing little with other lineages. **(c)** Principal component analysis (PCA) based on gene, TE and GC content and coverage of 30 *C. lupini* isolates, clustering ARs (green) and sub-telomeric regions (dark blue) with high TE density and core (red) and softcore (light blue) regions with high gene density and coverage. **(d)** Genome overview of Clup02 (lineage II) showing that ARs (light green) cluster together with transposable element (TE)-rich (bottom red line) and gene-poor (upper blue line) regions. A similar pattern is found for the sub-telomeric regions (gray, first and last 5% of each chromosome). Identified *Starship* elements are indicated by three boxes. On Chr 4, a large (382 kbp) AR is present, **(e)** which is absent from lineages I, III and IV and from the resistance-breaking isolate Clup10. The region contains nine predicted genes (Clup02_006741 to -6950) related to stress, including two cytochrome P450s, a necrosis-inducing protein (NPP1) and a major facilitator superfamily (MFS) transporter (**Table S4**).

Additionally, although single-marker GWAS revealed no significant associations between methylation and virulence (eAUDPC), a multi-layer genomic prediction approach identified two candidate methylation markers consistently selected across all cross-validation folds, improving predictive performance (r = 0.438, RMSE = 0.362). Notably, one marker corresponding to an unknown TE (MYCMOB1.1_FAMILY-38666-HELSP._DA_7797) was located within AR4, further suggesting a link between AR4 and virulence. The second marker was found in the telomeric region of chromosome 7 and corresponds to an unknown TE (MYCMOB1.1_FAMILY-189669-COLSIM_NE_13196) located 200 bp from Clup04_012445, which encodes a C6 zinc finger protein, a protein family also often associated with virulence.

### Lineage-specific variation in accessory chromosome 11

Consistent with previous reports (Alkemade *et al*., 2024), we identified a TE-rich (46%) mini accessory chromosome (0.52 Mbp) in *C. lupini* with a low GC content (40.2%; **Fig. 3c** and **S8**). Apart from two, the predicted genes on AC11 were not expressed during lupin colonization, and most were annotated as hypothetical proteins with no known function, revealing no obvious virulence candidates (**Fig. S10, Table S4**). While AC11 was entirely absent from lineage I, lineages III and IV harboured highly syntenic AC11 variants, but AC11 of lineage IV was considerably shorter (0.45 Mbp), suggesting progressive AC11 degeneration across the species (**Fig. 3c**). AC11 is also present in the closely related *C. abscissum* (**Fig. 1a**), indicating that the common ancestor likely also carried this AC.

**Figure 3.**
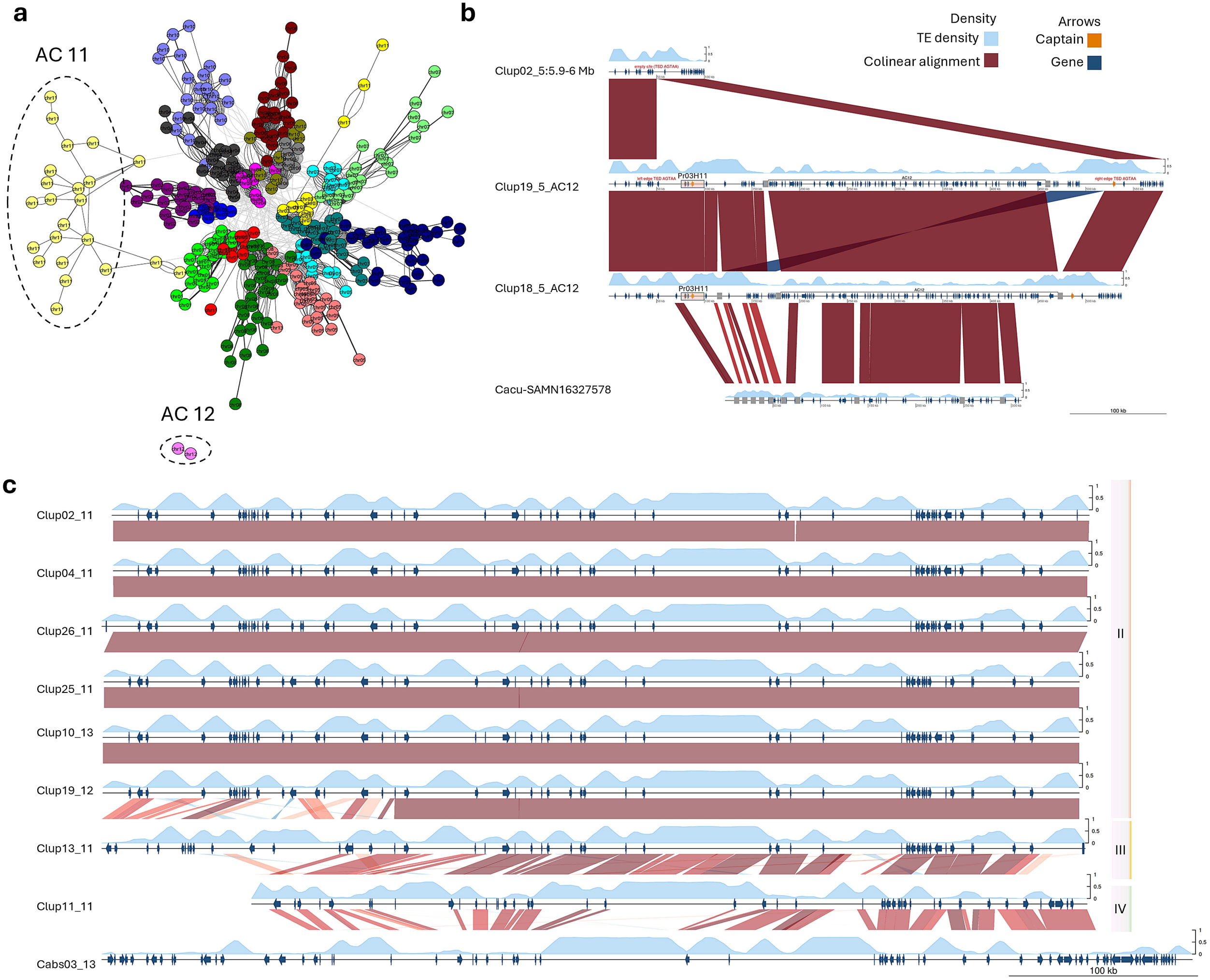
Pangenome visualization of *Colletotrichum lupini* and comparative analysis of accessory contigs AC11 and AC12. **(a)** Pangenome overview of *C. lupini* illustrating communities of genomic sequences clustered based on nucleotide similarity. Communities are grouped and arranged according to their correspondence to chromosomes of the reference genome Clup02. **(b)** Comparative alignment of accessory contig AC12 across *C. lupini* isolates and *C. acutatum*. AC12 is absent from the reference isolate Clup02 but shows high nucleotide similarity to a genomic region in *C. acutatum*, suggesting a potential horizontal transfer event between species. **(c)** Comparative alignment of accessory chromosome AC11 across *C. lupini* isolates and the closely related species *C. abscissum*. AC11 exhibits lineage-specific differences in length and genomic structure within *C. lupini*, while homologous sequences are also present in *C. abscissum*, suggesting that AC11 was present in the common ancestor of both species and lost in *C. lupini* lineage I.

### *Phoenix Starships* carry variable cargo genes associated with virulence

Giant mobile genetic elements known as *Starships* contribute to fungal adaptation and facilitate HGT, as previously demonstrated in *C. lupini* (Menicucci *et al*., 2026). We identified seven *Starship* elements in *C. lupini*, including three *Phoenix* elements (Ph01H02, Ph01H03 and Ph04H01) in all clonal lineage II isolates (**Fig. 4a**, **Table S5**), except for Clup27, which lacks Ph01H03. *Phoenix Starships* in *C. lupini* are not only more abundant but also considerably longer (>78.7 kbp) than those found in closely related species such as *C. nymphaeae* (<48.8 kbp; **Fig. 4b**).

**Figure 4.**
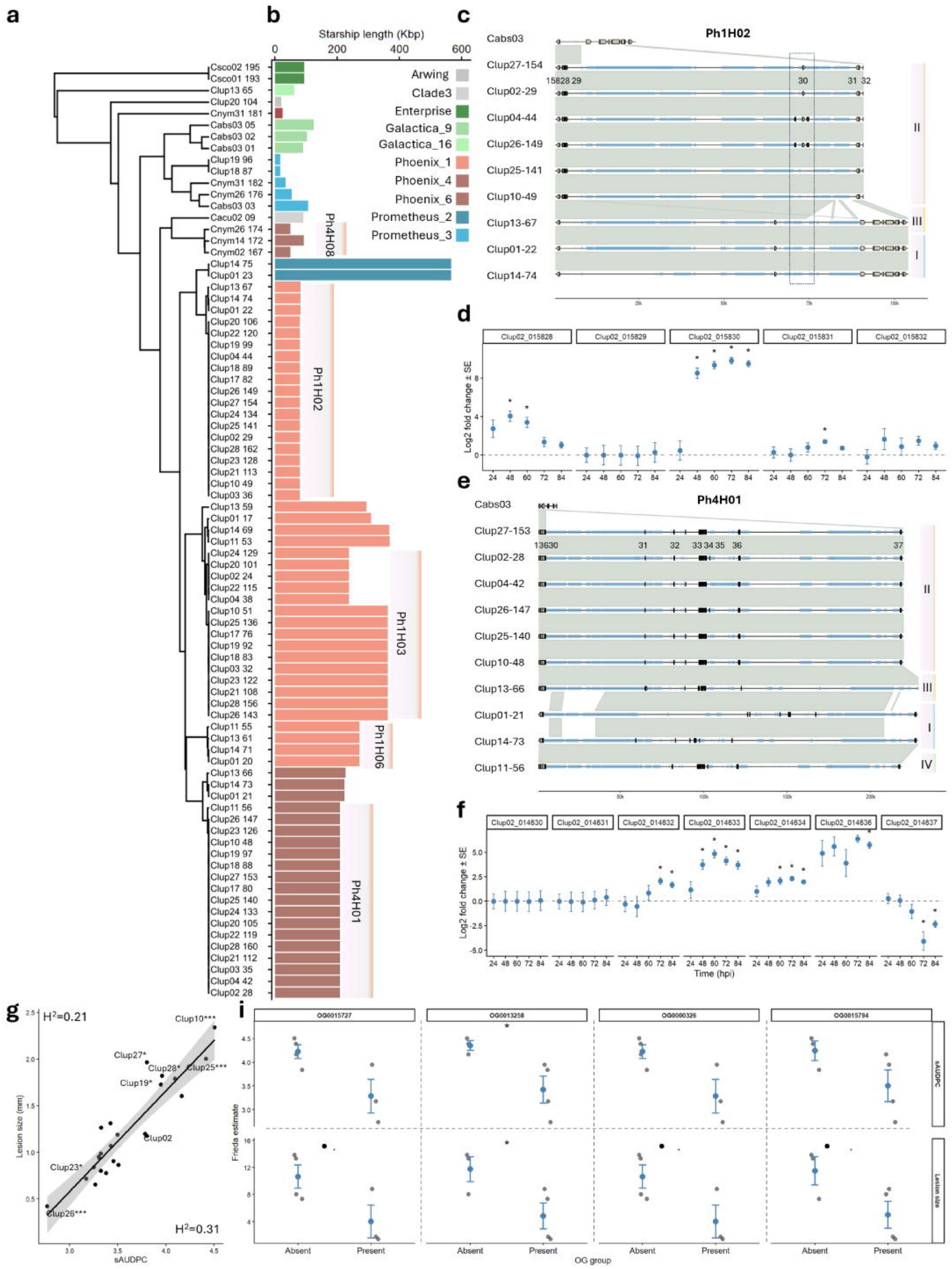
*Starships* mobilize adaptive traits and generate allelic diversity among *Colletotrichum lupini* strains. **(a)** Phylogenetic relationships among *Starship* elements identified within the *Colletotrichum acutatum* species complex, inferred from k-mer-based sequence similarity. The scale bar indicates Mash distance, reflecting differences in k-mer composition. *Starship* families and haplotypes are indicated by coloured bars and are listed in **Table S5**. **(b)** Lengths of the corresponding *Starship* elements, expressed in kbp. **(c)** *Phoenix* element (Ph01H02) located on chromosome 10 of reference isolate Clup02, illustrating presence–absence variation in putative virulence-associated genes. Notably, a gene (Clup02_015830) encoding a predicted necrosis-inducing protein (NPP1) is absent from the resistance-breaking isolates Clup25 and Clup10. **(d)** Expression of Clup02 cargo and flanking genes at different time points during white lupin infection, showing high expression of Clup02_015830. Asterisks indicate significant differences compared to expression in culture at 24 hpi (t-test; * p < 0.05). **(e)** *Phoenix* element located on chromosome 9 of isolate Clup02, illustrating presence–absence variation in three encoded cargo genes. **(f)** Expression of Clup02 cargo and flanking genes at different time points during white lupin infection, showing high expression of *Starship* cargo. **(g)** Virulence variability within clonal lineage II on “tolerant” white lupin cultivar Frieda, with mean lesion size (mm) on the y-axis and standardized area under the disease progress curve (sAUDPC) on the x-axis. Broad-sense heritability (H^2^) is indicated on each axis per disease assessment. Reference isolate Clup02 and isolates differing significantly from the overall mean are indicated (t-test; * p < 0.05, ** p < 0.01, *** p < 0.001). **(i)** Virulence of significant isolates separated by presence or absence of cargo gene orthogroups. OG0015727, OG0013258 (Clup02_015830) and OG0000326 belong to Ph01H02, and OG0015794 (Clup02_014635) belongs to Ph04H01 (**Tables S4** and **S5**). Asterisks (*) indicate significant differences (t-test; * p < 0.05) and dots (●) indicate p < 0.1.

*Starship* Ph01H02, which is absent from lineage IV, is located on chromosome 10 of the Clup02 reference genome. Its cargo gene content varies among isolates with different virulence phenotypes on the tolerant white lupin cultivar Frieda. The weakly virulent isolates Clup26 and 23 carry three cargo genes, the moderately virulent isolate Clup02 carries one, whereas the resistance-breaking isolates Clup10 and Clup25 lack all cargo genes entirely (**Fig. 4c, g**). The three predicted cargo genes encode a highly expressed secreted necrosis-inducing effector protein (NPP1; Necrosis-inducing Phytophthora Protein 1; **Fig. 4d**) and two proteins of unknown function, one of which is predicted to be secreted. The absence of these three genes corresponds with high virulence among isolates showing significantly different virulence patterns (**Fig. 4g, i**). However, the absence of cargo genes does not necessarily increase virulence, as isolates Clup03 and Clup22 lack all cargo genes but show only moderate virulence, suggesting that multiple factors are involved.

*Starship* Ph04H01, conserved across *C. lupini* and located on chromosome 9 of Clup02, contains six to seven genes in lineage II (**Fig. 4e**). These include an F-box cyclin protein, several uncharacterized genes, and an expressed metallopeptidase (Clup02_014632) showing high similarity to *C. truncatum* but not to members of the CaSC, suggesting HGT (**Fig. S11**). Although expression data were unavailable for Clup02_014635, encoding a triphosphate hydrolase, this gene lies between two highly expressed genes and is absent from highly virulent isolates (**Fig. 4f**). Directly adjacent to this *Starship* element is a highly expressed putative isocyanide–nonribosomal peptide (NRP) biosynthetic gene cluster, associated with pathogenesis and enriched in fungal pathogens.

The Phoenix *Starship* Ph01H03, located on chromosome 1 of the Clup02 reference genome, carries twelve genes in all isolates except the virulent isolate Clup25, which lacks the highly expressed Clup02_001618 (**Fig. S12**). The element also contains a putative hybrid polyketide synthase–nonribosomal peptide synthetase (PKS-NRPS) biosynthetic gene cluster, and is highly expressed upon white lupin infection (**Fig. S12)**, consistent with previous findings (Menicucci *et al*., 2026). This *Starship* was previously implicated in virulence (Menicucci *et al*., 2026), although its absence in Clup27 did not affect virulence (**Fig. S5**). In line with Menicucci *et al*. (2026), two predicted genes (Clup02_001616 and 001617), encoding a haem peroxidase and a cytochrome P450, respectively, show signatures of HGT with the fungal plant pathogens *Pyrenophora teres* and *Microdochium nivale* (**Fig. S13**).

### Lineage-specific *Starships* reveal additional variation in putative virulence factors

A fourth *Phoenix Starship* was identified on chromosome 4 of Clup01 in isolates belonging to lineages I, III, and IV, but was absent from lineage II (**Fig. S14**). This *Starship* contains two genes, including one encoding a mannitol dehydrogenase (MDH/MTD) domain-containing protein, which is often implicated in fungal virulence and pathogenesis. Lineage I isolates, including Clup01 (Ukraine) and Clup14 (Peru), carry a *Prometheus Starship* that was not detected in other lineages. The Peruvian isolate Clup13, the only representative of lineage III, harbours a unique *Starship* belonging to the *Galactica* superfamily (**Fig. S14**).

Within lineage II, the Swiss isolates Clup18 and Clup19 carry a small (15.5 kbp) intact *Prometheus Starship* with a complete captain gene and no signs of RIP mutations (GC content = 52%), which is absent from all other *C. lupini* isolates, suggesting a recent insertion (**Table S5**). This element contains three duplicated genes, encoding an NPP1 protein and a C2H2 zinc-finger domain-containing protein, both suspected virulence factors. Overall, the presence/absence variation of *Starship* elements and their respective cargo within and between clonal lineages seems to play an important role in virulence and host range.

### Recent horizontal transfer of a *Starship*-like element in two Swiss strains

Whole-genome all-vs-all alignments were performed to calculate pairwise sequence similarity between chromosomes and to group contigs into communities based on Clup02 chromosome names. Clustering these communities revealed a variable core, AC11, and a 290-kbp region present in Swiss isolates Clup18 and 19 that showed no similarity to any other sequence in *C. lupini*, which we refer to as AC12 (**Fig. 3a**). Remapping the raw Clup19 ONT reads to the Clup19 assembly identified reads spanning from contig Clup19_5 into AC12 and from AC12 into Clup19_11, indicating that AC12 is a novel insertion in contig 5 (chr5) of Clup19 and Clup18 (**Fig. S15**). The misassembly is likely caused by an insertion site present twice (T), at the end of contig 5 and the beginning of contig 11 but assembled only in contig 11. AC12 is located close to the *Prometheus Starship* element identified in Clup18 and Clup19, between two potential captain genes. The element itself has a GC content of 52.65% and a TE content of 17%, and carries 67 predicted genes that are related to stress and often associated with *Starship* cargo genes (**Table S4**). Homologs of these genes were not present in *C. lupini* but were found across the *Colletotrichum* genus. The contig also contains an unclassified TE (MYCMOB1.1_FAMILY-177786-FUSPOA_NE), first identified in *Fusarium* and otherwise absent from *C. lupini.* BLAST searches of the region against all available fungal genomes revealed high sequence identity (99%) with seven *C. acutatum* isolates, suggesting horizontal transfer from this species (**Fig. 3b**). As this element is only found in two *C. lupini* isolates collected in 2021 and 2022 in the same region in Switzerland, the transfer likely occurred recently, highlighting the genomic flexibility of this clonal pathogen.

### A mobile mitochondrial element is shared across CaSC species

To further investigate genomic diversity within *C. lupini*, we compared mitochondrial genomes across *C. lupini* and the CaSC (**Table S3**). Phylogenetic analysis of conserved mitochondrial genes largely recapitulated the nuclear phylogeny, resolving the four *C. lupini* clonal lineages and five major CaSC clades (**Fig. 5a**). Mitochondrial genomes showed high synteny within *C. lupini*, except for a distinct 5.7-kbp element present in lineage II but absent from the other three lineages (**Fig. 5a**). This element, with nearly identical sequences (>98% identity), was also detected in isolates of *C. godetiae* and *C. nymphaeae*, suggesting interspecific horizontal transfer. In all three species, the element occupies the same genomic position between *cox3* and *nad6*, flanked by tRNA genes (**Fig. 5a, c-d**).

**Figure 5.**
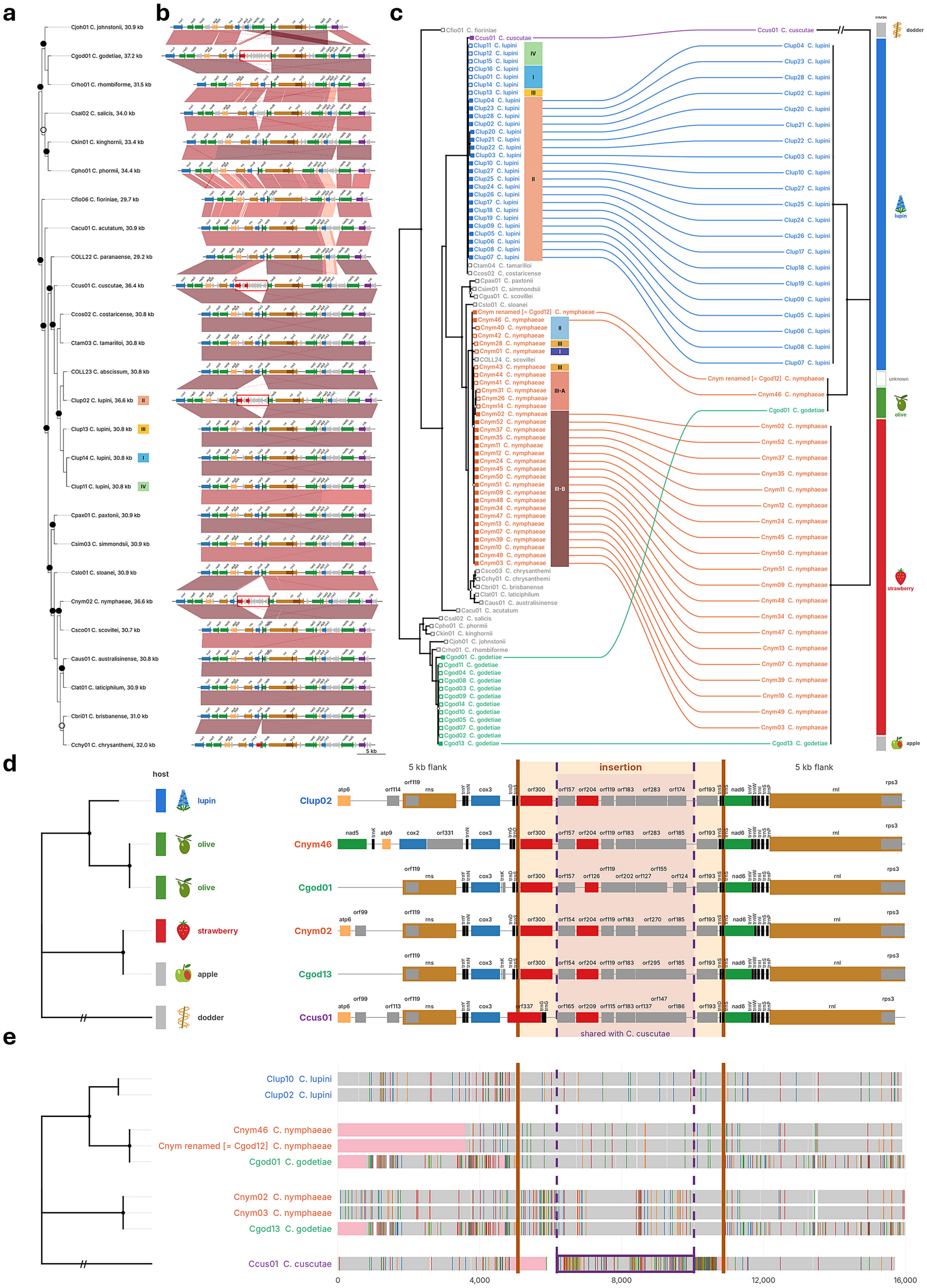
Mitogenome phylogeny and mobile genetic elements. **(a)** Mitochondrial phylogeny across the *C. acutatum* species complex (CaSC) based on 17 core mitochondrial genes. **(b)** Mitochondrial synteny across the CaSC, showing the presence and absence of a mobile element, present in *C. lupini* lineage II, *C. nymphaeae*, *C. godetiae* and *C. cuscutae*. **(c)** Nuclear phylogeny based on 753 conserved BUSCO genes across the CaSC, indicating presence/absence of the mobile element by empty or filled squares. For *C. lupini* and *C. nymphaeae* (Alkemade et al., 2026) clonal lineages are indicated. The phylogeny is linked to the phylogeny of the mobile element, showing *that C. godetiae* and *C. nymphaeae* isolates found on olive or strawberry and apple carry the identical element. Within *C. nymphaeae*, the mobile element is lineage-specific, with one variant in lineage II and one in lineage III-B. **(d)** Overview of the mobile element across the different CaSC species, showing that the insertion is always at the same position, between two tRNAs flanked by *cox3* and *nad6.* **(e)** Nucleotide similarity of the mobile elements, confirming two identical elements shared between *C. nymphaeae* and *C. godetiae*, strongly suggesting horizontal transfer. The element of *C. cuscutae* is more divergent than the others.

To further investigate its distribution, we assembled mitochondrial genomes from all publicly available CaSC genomic resources (**Table S3**). The element was detected in two *C. godetiae* isolates, in all clonal lineage III-B isolates of *C. nymphaeae*, and in two *C. nymphaeae* isolates belonging to lineage II (Alkemade *et al*., 2026). Phylogenetic analysis identified four distinct variants of the element, including two with identical sequences shared between *C. nymphaeae* and *C. godetiae* (**Fig. 5b-c**), and a more divergent variant in *C. cuscutae*. Variants 1 and 2 occur in *C. nymphaeae* lineages III-B and II, respectively, with each variant also found in a different *C. godetiae* isolate, suggesting at least two independent horizontal transfer events between these species.

The 5.7-kbp element contains eight predicted genes, most encoding hypothetical proteins (**Table S4**). BLAST searches of three predicted genes (*orf193*, *orf204*, and *orf300*), encoding a hypothetical protein and two GIY-YIG homing endonucleases, respectively, revealed homologs across diverse fungal taxa. The closest matches were found in the plant pathogen *Neopestalotiopsis cubana* (**Fig. S16a**), which also shows a similar element (**Fig. S16b**), suggesting a possible evolutionary link to this distantly related species. Together, the patchy distribution across CaSC species, identical multigene sequences shared between species, and homologs in distantly related fungi strongly support horizontal transfer of the intact element. To our knowledge, this represents the first reported case of interspecific horizontal transfer of an intact, multigene mobile element between fungal mitochondrial genomes.

## Discussion

The fungal plant pathogen *C. lupini* comprises four described clonal lineages (Alkemade *et al*., 2023), with lineage II distributed worldwide. Sampling of *C. lupini* between 2021 and 2025 in Switzerland and Germany identified only lineage II isolates, as expected. We confirm that isolates belonging to clonal lineage II are indistinguishable based on conventional population genetic analyses and phylogenetics (Alkemade *et al*., 2024). Despite this apparent genetic uniformity, the collected isolates exhibit distinct virulence profiles on white lupin, with some overcoming the tolerance of the cultivar Frieda. As Frieda is considered an important source of anthracnose resistance (Alkemade *et al*., 2022; Schwertfirm *et al*., 2024; Patyi *et al*., 2026), this decline in tolerance could have a significant impact on recent advances in white lupin resistance breeding. We demonstrate that mobile genetic elements in both the nuclear and mitochondrial genomes, as well as accessory regions (ARs), represent hotspots of genomic variation. These findings provide potential explanations for the observed differences in virulence and offer new insights into the mechanisms underlying adaptation in clonal fungal pathogens.

We show that *C. lupini* contains more abundant and larger *Starship* elements than other members of the CaSC, such as *C. nymphaeae* (Alkemade *et al*., 2026), resembling patterns observed in certain *Verticillium* species (Sato *et al*., 2025). This higher number might be explained by the inflated TE content of *C. lupini* compared to its close relatives. TE-dense regions are more plastic and subject to weaker purifying selection, allowing more room for novel genetic introductions such as *Starships* (Faino *et al*., 2016; Lorrain *et al*., 2021; Sato *et al*., 2025). This model is also plausible in reverse, with *Starships* introducing active TEs into the *C. lupini* genome (Griem-Krey *et al*., 2026), causing the relatively recent TE bursts within the species. In line with the observed shift in TE content, the massive LTR retrotransposon bursts in *C. lupini* likely coincided with its speciation and host specialization (Belyayev, 2014; Hoffmann *et al*., 2015). Similar patterns of species diversification by TE bursts have been observed in the fungi causing wheat blast (Baril *et al*., 2025) and soybean rust (Gupta *et al*., 2023), as well as in *Drosophila* (Wei *et al*., 2022) and woodpeckers (Manthey *et al*., 2018). Together, these observations suggest that sudden TE amplification may represent a widespread mechanism contributing to genomic innovation and evolutionary diversification.

Despite the species’ strong TE proliferation and activity during lupin colonization (Alkemade *et al*., 2024), no strong intra-lineage TE diversity was observed. In contrast, considerable intra-lineage diversity was observed in *Starships*, which drive genome plasticity and HGT in fungi (Gluck-Thaler *et al*., 2022; Urquhart *et al*., 2023). The chromosome 1 *Phoenix Starship* (Ph01H03), previously shown to contain a biosynthetic gene cluster, to be a vehicle of HGT, and to be implicated in virulence on white lupin (Menicucci *et al*., 2026), was conserved in nearly all lineage II isolates but was absent from the German isolate Clup27. However, its absence in Clup27 did not reduce virulence, suggesting the existence of alternative virulence pathways. The other two *Phoenix Starships* present in lineage II show presence/absence variation in their cargo genes that correlates with the observed virulence on white lupin. Notably, all cargo genes, including a highly expressed predicted necrosis-inducing protein (NPP1), were absent from Ph01H02 in the highly aggressive isolates Clup10 and Clup25. Although necrosis-inducing proteins can promote pathogenicity (Gijzen & Nürnberger, 2006; Triantafyllopoulou *et al*., 2024), they may also trigger plant immune responses through host recognition (Böhm *et al*., 2014; Albert *et al*., 2015). Their absence could potentially facilitate immune evasion, consistent with the loss of recognized effector genes as a mechanism of adaptation in other fungal plant pathogens (Gout *et al*., 2007; Sánchez-Vallet *et al*., 2018). However, whether NPP1 is recognized by white lupin remains unknown. A similar pattern was observed for the chromosome 9 *Phoenix Starship* (Ph04H01), which showed presence/absence variation in highly expressed cargo genes that correlated with virulence on white lupin. These findings suggest that variation in *Starship* content, rather than the gain or loss of the entire element, may contribute to virulence diversification. Temporal variation in *Starship* content has also been reported in the clonal lineage III-B of *C. nymphaeae* (Alkemade *et al*., 2026) and the clonal species *Verticillium nonalfalfae* (Alkemade *et al*., 2025b), highlighting the potential of these elements to drive adaptive evolution in clonal fungi.

In contrast to the predominantly cargo-associated variation within lineage II, clonal lineages differed substantially in *Starship* presence, length, and cargo gene composition. This lineage-specific diversity may contribute to host-associated adaptation, as previous studies reported distinct virulence patterns between *C. lupini* lineages on white and Andean lupin (*L. albus* and *L. mutabilis*; Alkemade *et al*., 2021b, 2023). Given the role of *Starships* in mobilizing adaptive genes (Urquhart *et al*., 2022, 2024), their diversification may have contributed to these differences. Together, our findings suggest that *Starships* influence virulence through cargo gene variation and that differences in *Starship* repertoires potentially contribute to host-associated adaptation across lineages.

The *C. lupini* pangenome revealed substantial accessory genome variation despite the pathogen’s predominantly clonal population structure. Accessory chromosome 11 (AC11; Alkemade et al. 2024) was absent from lineage I, varied in size among the other lineages, and was present in the closely related *C. abscissum*, suggesting its presence in a common ancestor followed by progressive loss. Its function remains unclear, as no genes with predicted functions were identified, similar to accessory chromosomes in *C. nymphaeae* and *C. graminicola* (Becerra et al. 2023; Alkemade et al. 2026) but contrasting with pathogenicity-associated chromosomes in *C. asianum* and *Fusarium oxysporum* (Ma et al. 2010; Wang et al. 2023). A second accessory region on chromosome 4, enriched in TEs and highly expressed putative virulence genes, was more widespread in lineage II than previously reported (Alkemade et al. 2024), highlighting the importance of long-read assemblies for resolving TE-rich regions. Similar TE-rich accessory regions have been associated with genome plasticity and hotspots for effector evolution (Faino *et al*., 2016; Sampaio & Croll, 2025). The absence of the chromosome 4 AR from the highly aggressive Clup10 isolate suggests that these genes are not essential for high virulence on white lupin cultivar Frieda, but could be important for virulence in other cultivars (Li *et al*., 2020). Finally, a unique AR located in a TE-dense region and found only in two Swiss lineage II isolates showed high similarity to *C. acutatum* and contained a captain-like gene adjacent to a potentially active *Prometheus Starship* element, strongly indicating horizontal transfer. Its proximity to the *Starship* element and two captain genes further suggests a possible role for *Starship*-like mobilization. The presence of 67 predicted genes, including potential stress-related cargo, suggests that AC12 could contribute to adaptive variation, although its functional significance remains unknown. Together, these findings highlight unexpected accessory genome plasticity in an otherwise clonal pathogen.

Besides the nuclear genome, mitochondrial variation revealed further evidence of horizontal genetic exchange in *C. lupini*. Fungal mitogenomes vary considerably in size, largely due to differences in intron content, intron-encoded ORFs and mobile selfish elements typically driven by GIY-YIG homing endonucleases (HEs; Torriani *et al*., 2014; Xiao *et al*., 2017; Megarioti & Kouvelis, 2020). In lineage II, we identified a 5.7-kbp mitochondrial element containing eight ORFs, including two GIY-YIG HEs, which was absent from the other clonal lineages. We found nearly identical copies of this element across several species of the *C. acutatum* species complex, suggesting horizontal transfer, potentially facilitated by overlapping host ranges (Damm *et al*., 2012). One possible transfer mechanism could be hyphal or conidial anastomosis, which can enable mitochondrial exchange without sexual reproduction (Vangalis *et al*., 2021). Notably, interspecific conidial fusion and mitochondrial movement have been demonstrated between *C. gloeosporioides* and *C. siamense* (Mehta & Baghela, 2021). Subsequent mitochondrial recombination, potentially facilitated by the HEs, could allow transferred mitochondrial regions to become integrated into recipient mitogenomes (Megarioti & Kouvelis 2020). As the element is always found in the same location in each mitogenome, between tRNAs flanked by *cox3* and *nad6,* these tRNAs may function as landmarks for the integration of this mobile element (Marschalek *et al*., 1989). Similarities of this element and its GIY-YIG HEs with the distantly related fungal pathogen *Neopestalotiopsis cubana* further suggest that this element moves across substantial evolutionary distances. Similarly, a mitochondrial GIY-YIG HE identified in the wheat pathogen *Zymoseptoria tritici* showed a patchy distribution across distantly related ascomycetes, consistent with horizontal transfer (Skakov *et al*., 2026). To our knowledge, this is the first report of a mitochondrial multigene mobile element exceeding 5 kbp being horizontally transferred intact between distantly related species. However, a previous study (van Westerhoven *et al*., 2024b) described three distinct long variable regions (6–16 kbp) that were exchanged horizontally between mitochondrial genomes within the species *F. oxysporum.* Together, these findings indicate that mitochondrial horizontal transfer may represent an additional source of genetic variation in predominantly clonal fungal pathogens.

Despite its predominantly clonal reproduction, *C. lupini* lineage II exhibits substantial variation in virulence, with some isolates overcoming the tolerance of recently developed white lupin cultivars. Our pangenome analyses reveal unexpected genomic plasticity underlying this apparent genetic uniformity, driven by transposable elements, *Starships* and accessory regions in both nuclear and mitochondrial genomes. These dynamic regions may facilitate horizontal gene transfer between closely and distantly related species, providing new opportunities for adaptation without sexual recombination. Together, our findings challenge the assumption that clonal pathogens have limited evolutionary potential and highlight their capacity for rapid genomic change, with important implications for the durability of host resistance and future breeding strategies.

## Acknowledgments

We thank Sonja Reinhard for her technical support with ONT sequencing conducted as part of this study. This study received funding from the Horizon Europe project IPMorama, funded by European Union’s Horizon Europe research and innovation programme (ID: 101135348), SERI and UKRI. The new transcriptomics experiment was funded by the National Science Centre, Poland, project OPUS 23 (ID: 2022/45/B/NZ9/01397) and EU LiveSeeding (ID: 101059872). DC was supported by a grant from the Swiss National Science Foundation (ID: 229365).

## Author contributions

JAA performed the analyses and wrote the manuscript. MS performed base-calling and was involved in the data analysis. VSK performed virulence assays. SC performed DNA extraction and sequencing. IS analysed the mitochondrial genomes. SH helped with evolutionary shift analysis. AP supported the virulence assays and generated expression data. MK supervised the transcriptomics experiment and contributed to the editing process. ML and DC conceived and supervised the project. JAA, IS, SH, MS, ML and DC contributed to writing and editing.

## Data availability statement

The data that support the findings of this study are openly available in the Sequence Read Archive at https://www.ncbi.nlm.nih.gov/sra. The data sequenced in this study are available under accession number: PRJNA1567919 and PRJNA1567863. All individual accession numbers from this study and other public sources are listed in **Table S1** and **S2**. Generated assemblies and annotations are available at Zenodo (**Being processed**)

## Supporting information

**Fig. S1 Population structure of *Colletotrichum lupini*.** (a) Principal component analysis based on 17,064 SNPs called on refere nce genome Clup02 dividing C. lupini into 4 (I-IV) distinct lineages. (b) Network tree, showing the 4 major lineages. (c) STRUCTURE analysis showing low admixture between C. lupini lineages.

**Fig. S2 Ornstein–Uhlenbeck (OU) evolutionary shift analysis of TE content on long-read assemblies.** (a) TE content mapped within phylogenetic tree. Trait values displayed as TE content in Mbp. (b) OU-shifts per node. (c) Detected shifts plotted on phylogeny. (d) Largest observed OU-shifts, with numbers indicated on phylogenetic tree in c.

**Fig. S3 TE divergence landscape of *Colletotrichum cuscutae*.** The y-axis shows genomic proportion (Mb) occupied by each TE class and the x-axis indicates K2P distance. Peaks represent bursts of TE expansion, where younger elements (<0.2) indicate recent activity while older elements (>0.2) reflect ancestral bursts.

**Fig. S4 TE divergence landscape of *Colletotrichum lupini*.** The y-axis shows genomic proportion (Mb) occupied by each TE class and the x-axis indicates K2P distance. Peaks represent bursts of TE expansion, where younger elements (<0.2) indicate recent activity while older elements (>0.2) reflect ancestral bursts. Colours of TE subclasses are shown in Figure S3.

**Fig. S5 *Colletotrichum lupini* isolate virulence on white lupin.** (a-b) Virulence expressed in standardized area under the disease progress curve (sAUDPC). (d-e) Lesion size (mm) on white lupin stems at 7 days post inoculation (dpi). Red boxplots indicate virulence on susceptible cultivar Amiga and blue on resistant cultivar Frieda. Sequenced (Clup-) and non-sequenced (IPM-) isolates are separated by dashed line. Asterisks (* p < 0.05, ** p < 0.01, *** p < 0.001) indicate significant differences from the total average, indicated by dotted horizontal lines. H2 indicates broad-sense heritability per disease assessment method. (c & f) Variation in C. lupini isolate virulence on Amiga (c) and Frieda (f) visualized by plotting sAUDPC against lesion size.

**Fig. S6 Shared TE families across *Colletotrichum lupini.*** (a) Proportion of TE families per isolate allocated to core (present in all), softcore (present in > 85%), accessory (present in < 85%) and unique families. (b) Principal component analysis based on presence/absence matrix of TE families; Roman numerals indicate clonal lineages. (c) Heatmap clustering isolates based on TE family count, divided by TE subclass. Arrow indicates LINE TE with increased presence in Clup18 and Clup19.

**Fig. S7 TE derepression during white lupin infection.** (a) TE derepression profiles over the 4 timepoints (1, 12, 24 and 48 hours post inoculation (hpi)) per TE subclass. (b) Principal component analysis based on TE derepression. (c) Volcano plot showing the most differentially expressed TEs comparing 1 and 48 hpi. Data comes from Clup04 infection on white lupin cultivars Start (susceptible) and B23_21 (tolerant).

**Fig. S8 Colletotrichum lupini synteny based on reference genome Clup02.** Lineage II shows high similarity but Clup18 and 19 contain an additional contig 12, which is likely part of chromosome 5 (see Fig. S16).

**Fig. S9 Gene expression of accessory region found on chromosome 4 of Clup02 (AR4).** Differential expression compared to mycelium in culture of genes found on AR4 at 24, 48, 72 and 84 hours post inoculation (hpi). Showing three highly expressed genes encoding a necrosis-inducing protein (NPP1; Clup02_006943), a cyclic phosphodiesterase (Clup02_006942) and a NUDIX hydrolase (Clup02_006941). Asterisks indicate significant difference (t-test, * p < 0.05).

**Fig. S10 Gene expression of accessory chromosome 11 (AC11) of Clup02.** No differential expression of genes found on AC11 at 24, 48, 72 and 84 hours post inoculation (hpi). Asterisks indicate significant difference (t-test, * p < 0.05).

**Fig. S11 Phylogenetic tree of homologs of Clup02_014632 found on Starship Ph04H01.** No homologs are found in closely related Colletotrichum species but only in species of the distant truncatum, destructivum and gloeosporioides complexes.

**Fig. S12 Overview of Starship Ph1H03 located on chromosome 1 of Clup02.** (a) Alignment of Ph1H03 across C. lupini, with the metabolic cluster indicated in red on Clup02. (b) Expression of cargo genes, showing high expression of the metabolic cluster. Asterisks indicate significant difference (t-test, * p < 0.05).

**Fig. S13 Phylogenetic trees of Starship Ph01H03 cargo genes showing horizontal transfer.** Clup02_001616 has no homology within Colletotrichum but shows similarity with Pyrenophora and Microdochium, and Clup02_001617 shows similarity with Pyrenophora.

**Fig. S14 Overview of Starships found in *Colletotrichum lupini***. (a) Phoenix Starship located on chromosome 4 of Clup14 and absent in clonal lineage II. (b) Galactica Starship unique to lineage III.

**Fig. S15 Re-assembling chromosome 5 of Clup19.** (a) Read depth overview of contigs 5, 11 and 13. (b) Assembly overview of contigs 5, 13 and 11, with annotated Prometheus Starship element and insertion site (T) of AC12 (contig 13), flanking the contig and likely causing the misassembly. (c) Overview of overlapping raw Oxford Nanopore sequencing reads, showing overlap between contigs 5, 13 (AC12) and 11, suggesting they form one contig.

**Fig. S16 Mobile element found in mitochondria of *C. lupini, C. godetiae, C. nymphaeae* and *C. cuscutae*.** (a) Phylogenetic tree of orf300 and orf204, located on mobile element, showing similarity with the crop pathogens Neopestalotiopsis cubana and Chrysoporthe deuterocubensis. (b) Synteny plot between mitochondria showing the mobile element in Clup02, N. cubana and Ccus01.

Table S1 Isolate and genome details.

**Table S2 Transcriptomic data used in this study.**

**Table S3 Isolates used in mitogenome analysis.**

**Table S4 Genes of interest.**

Table S5 *Colletotrichum Starships* identified in this study.

