## Supplementary figures for "Mobile elements and accessory regions drive diversification of the clonal fungal plant pathogen *Colletotrichum lupini*": Clupini_supps_BioRix.docx

* **Correspondence**: [joris.alkemade@unine.ch](mailto:joris.alkemade@unine.ch), [mariateresa.lazzaro@fibl.org](mailto:mariateresa.lazzaro@fibl.org), [daniel.croll@unine.ch](mailto:daniel.croll@unine.ch)

**Supplementary Figures**

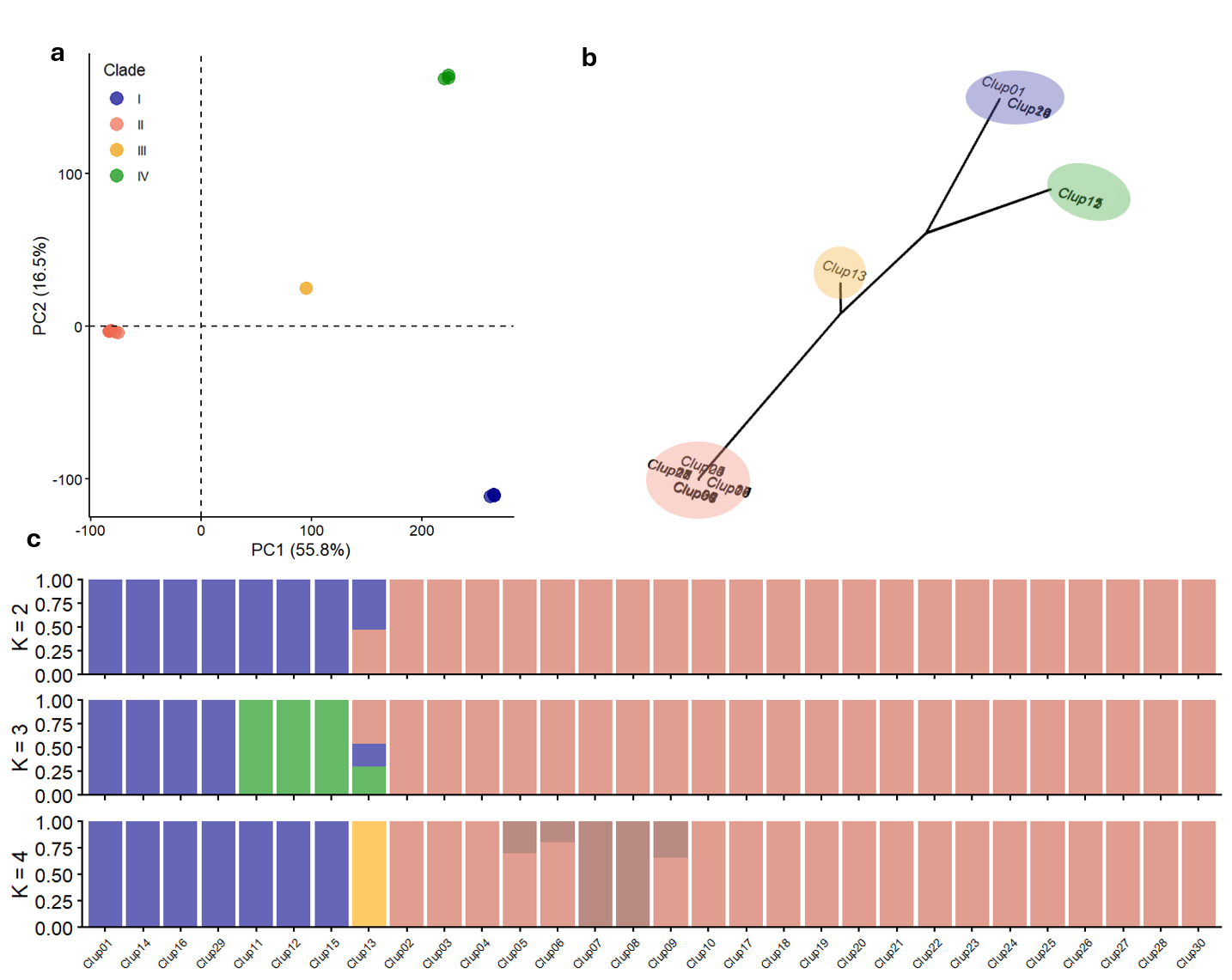

**Figure S1: Population structure of *Colletotrichum lupini*. (a)** Principal component analysis based on 17,064 SNPs called on reference genome Clup02 dividing *C. lupini* into 4 (I-IV) distinct lineages. **(b)** Network tree, showing the 4 major lineages. **(c)** STRUCTURE analysis showing low admixture between *C. lupini* lineages.

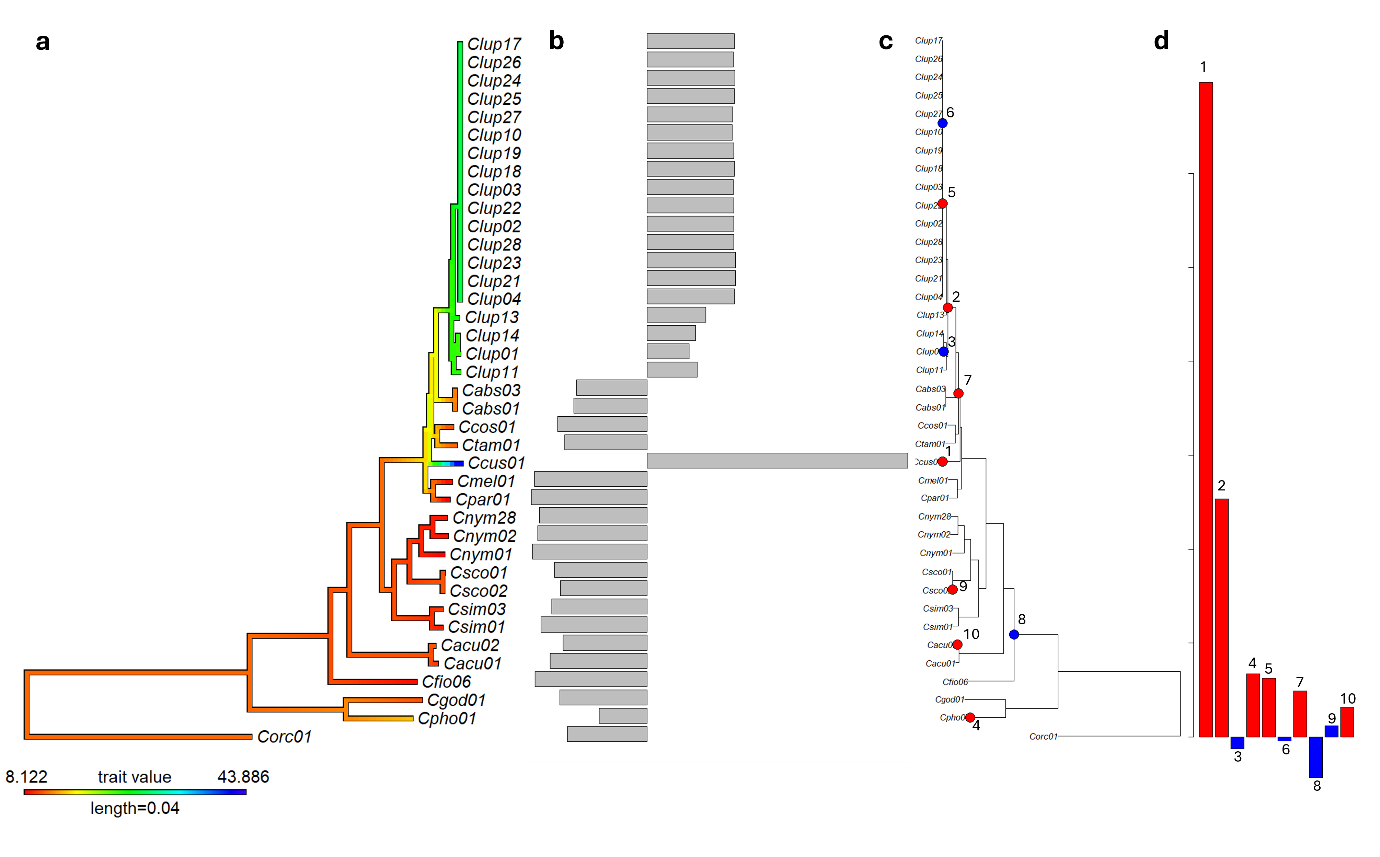

**Figure S2: Ornstein–Uhlenbeck (OU) evolutionary shift analysis of TE content on long-read assemblies. (a)** TE content mapped within phylogenetic tree. Trait values displayed as TE content in Mbp. **(b)** OU-shifts per node. **(c)** Detected shifts plotted on phylogeny. (**d)** Largest observed OU-shifts, with numbers indicated on phylogenetic tree in c.

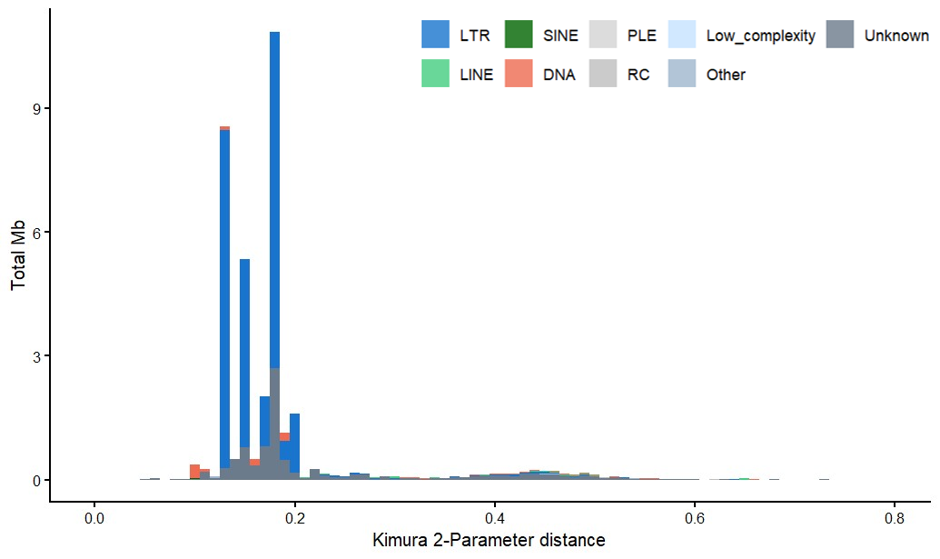

**Figure S3: TE divergence landscape of *Colletotrichum cuscutae*.** The y-axis shows genomic proportion (Mb) occupied by each TE class and the x-axis indicates K2P distance. Peaks represent bursts of TE expansion, where younger elements (<0.2) indicate recent activity while older elements (>0.2) reflect ancestral bursts.

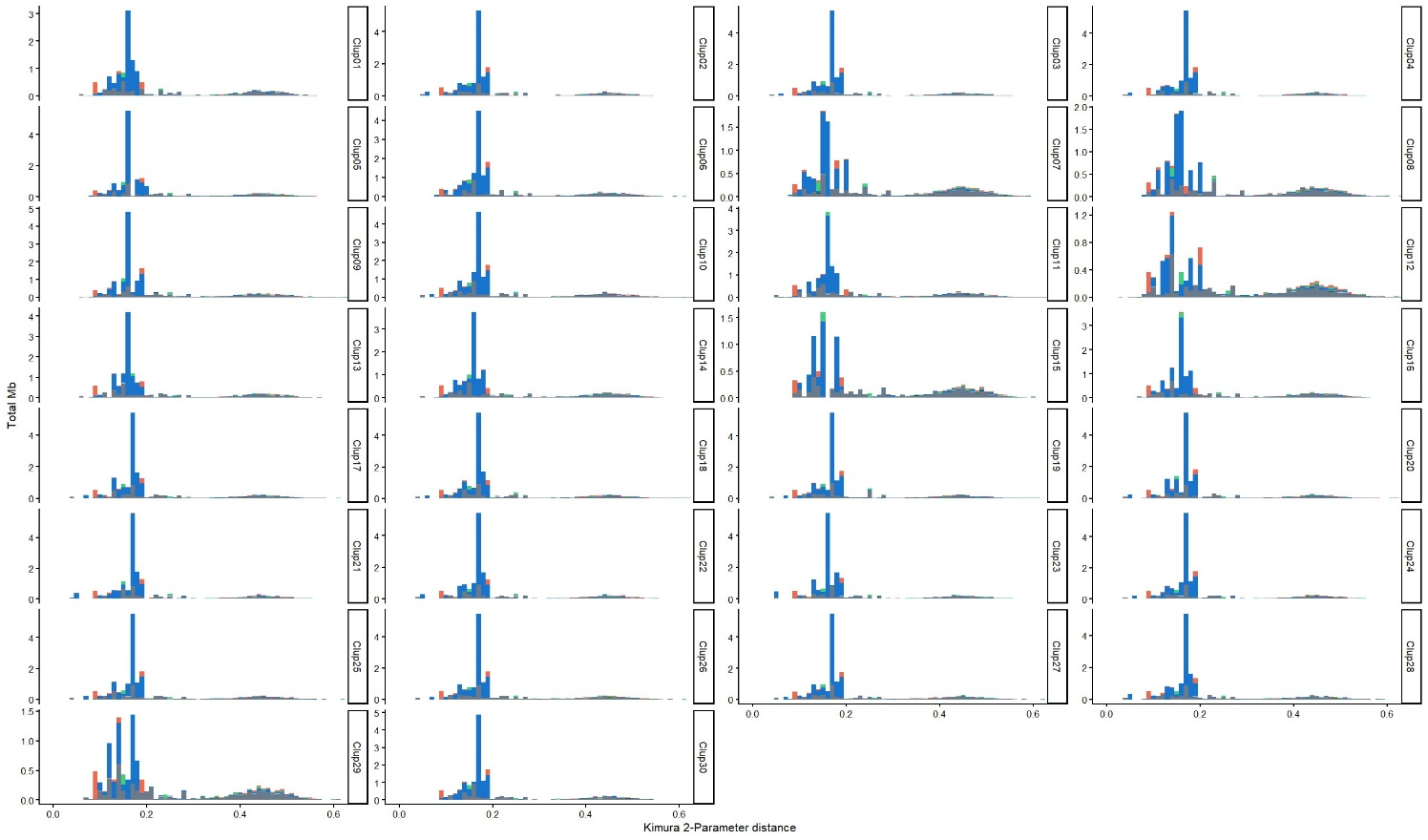

**Figure S4: TE divergence landscape of *Colletotrichum lupini*.** The y-axis shows genomic proportion (Mb) occupied by each TE class and the x-axis indicates K2P distance. Peaks represent bursts of TE expansion, where younger elements (<0.2) indicate recent activity while older elements (>0.2) reflect ancestral bursts. Colours of TE subclasses are shown in **Figure S3**.

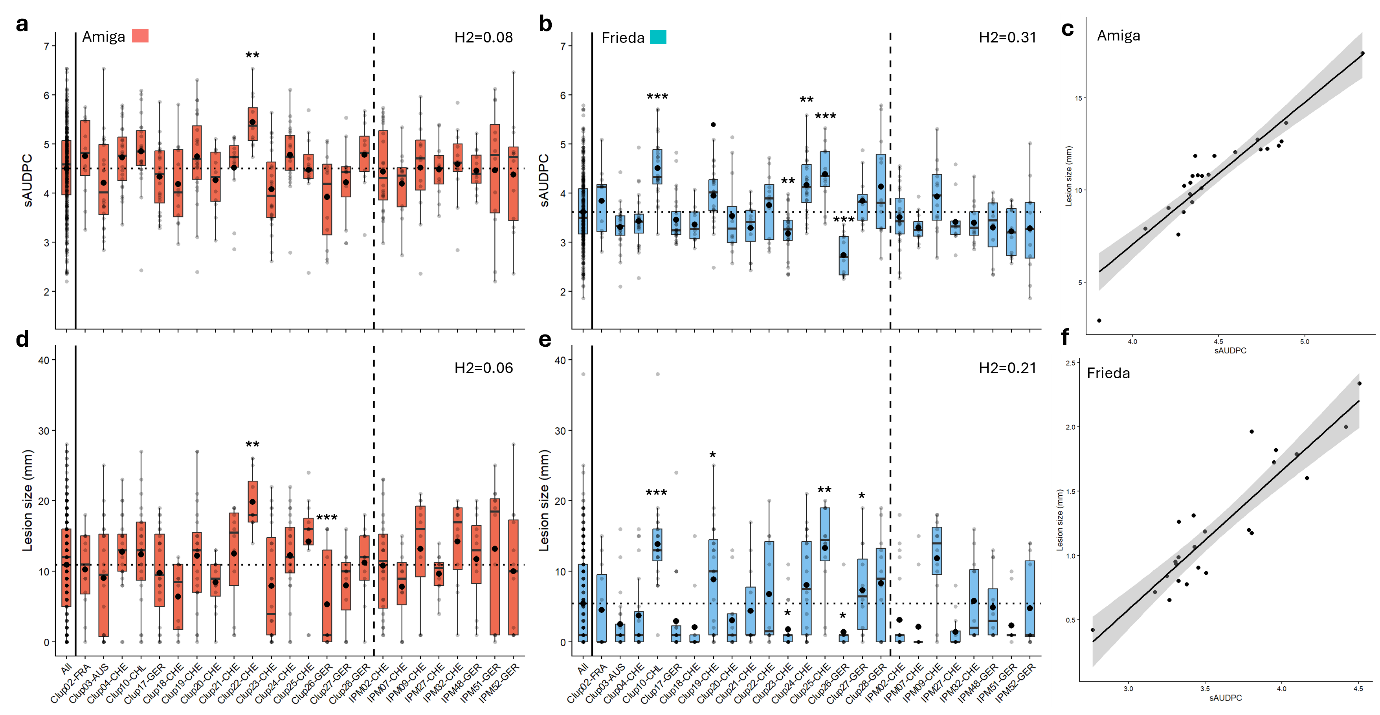

**Figure S5: *Colletotrichum lupini* isolate virulence on white lupin. (a-b)** Virulence expressed in standardized area under the disease progress curve (sAUDPC). **(d-e)** Lesion size (mm) on white lupin stems at 7 days post inoculation (dpi). Red boxplots indicate virulence on susceptible cultivar Amiga and blue on resistant cultivar Frieda. Sequenced (Clup-) and non-sequenced (IPM-) isolates are separated by dashed line. Asterisks (* p < 0.05, ** p < 0.01, *** p < 0.001) indicate significant differences from the total average, indicated by dotted horizontal lines. H2 indicates broad-sense heritability per disease assessment method. **(c & f)** Variation in *C. lupini* isolate virulence on Amiga **(c)** and Frieda **(f)** visualized by plotting sAUDPC against lesion size.

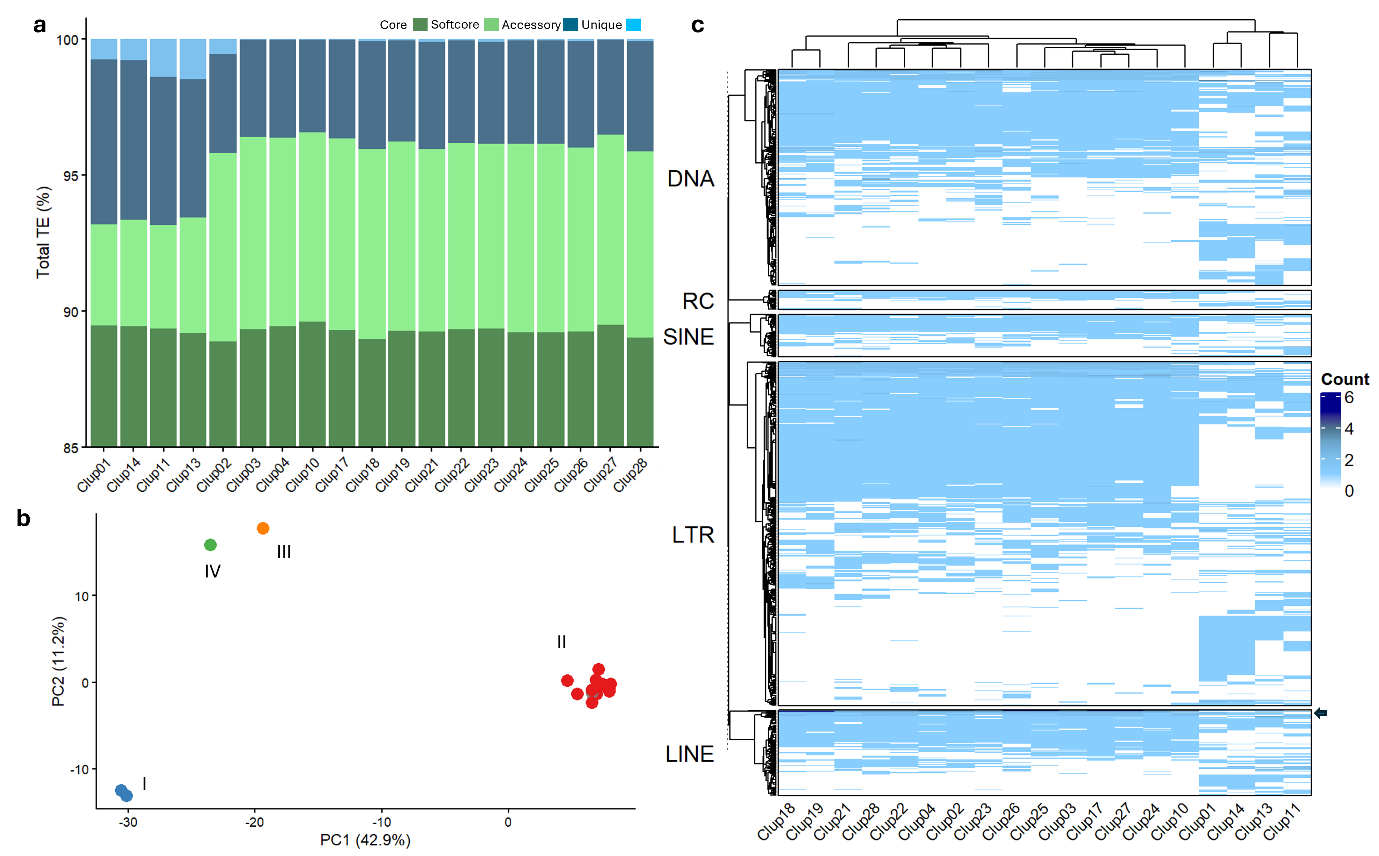

**Figure S6: Shared TE families across *Colletotrichum lupini.* (a)** Proportion of TE families per isolate allocated to core (present in all), softcore (present in > 85%), accessory (present in < 85%) and unique families. **(b)** Principal component analysis based on presence/absence matrix of TE families; Roman numerals indicate clonal lineages. **(c)** Heatmap clustering isolates based on TE family count, divided by TE subclass. Arrow indicates LINE TE with increased presence in Clup18 and Clup19.

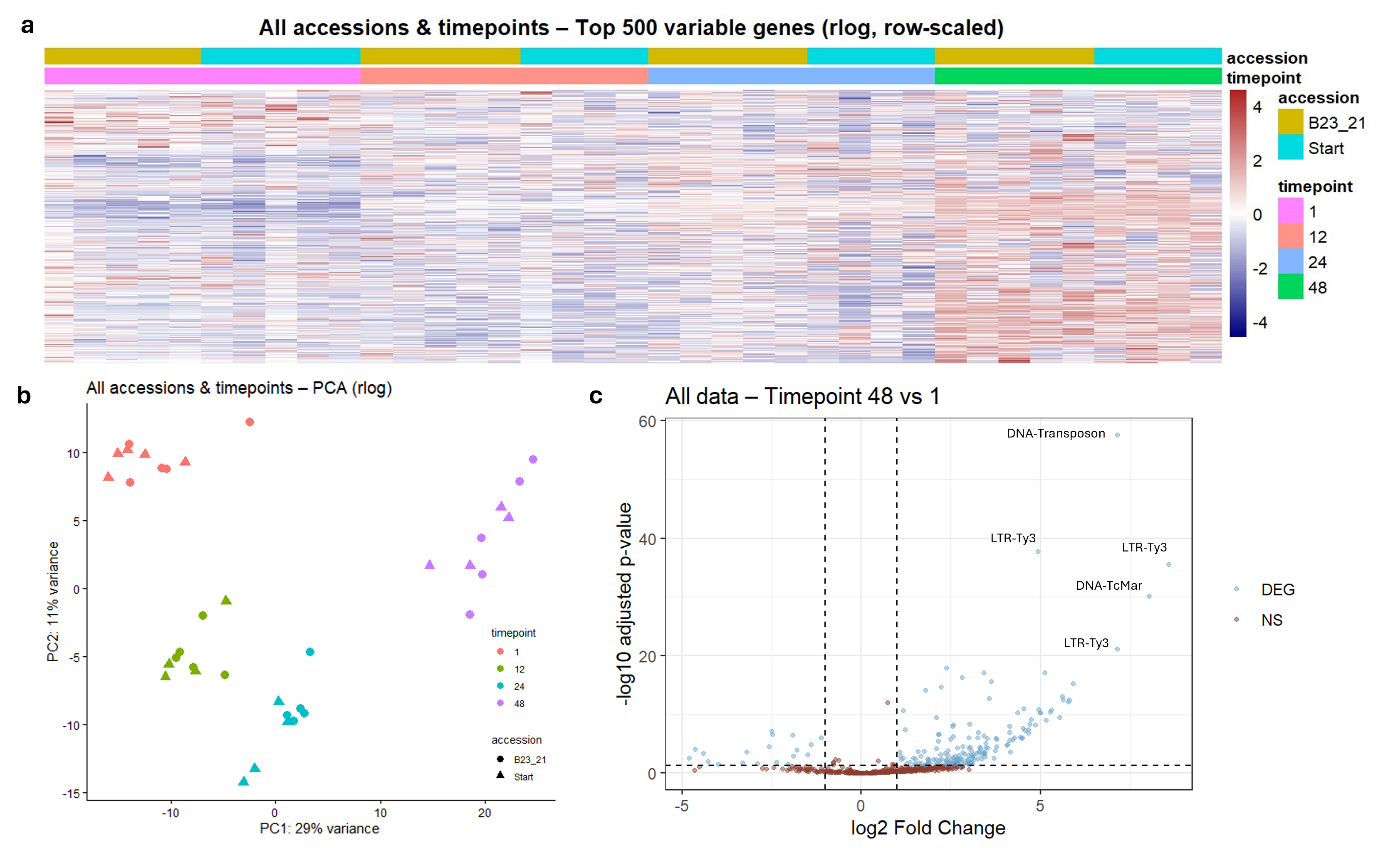

**Figure S7: TE derepression during white lupin infection. (a)** TE derepression profiles over the 4 timepoints (1, 12, 24 and 48 hours post inoculation (hpi)) per TE subclass. **(b)** Principal component analysis based on TE derepression. **(c)** Volcano plot showing the most differentially expressed TEs comparing 1 and 48 hpi. Data comes from Clup04 infection on white lupin cultivars Start (susceptible) and B23_21 (tolerant).

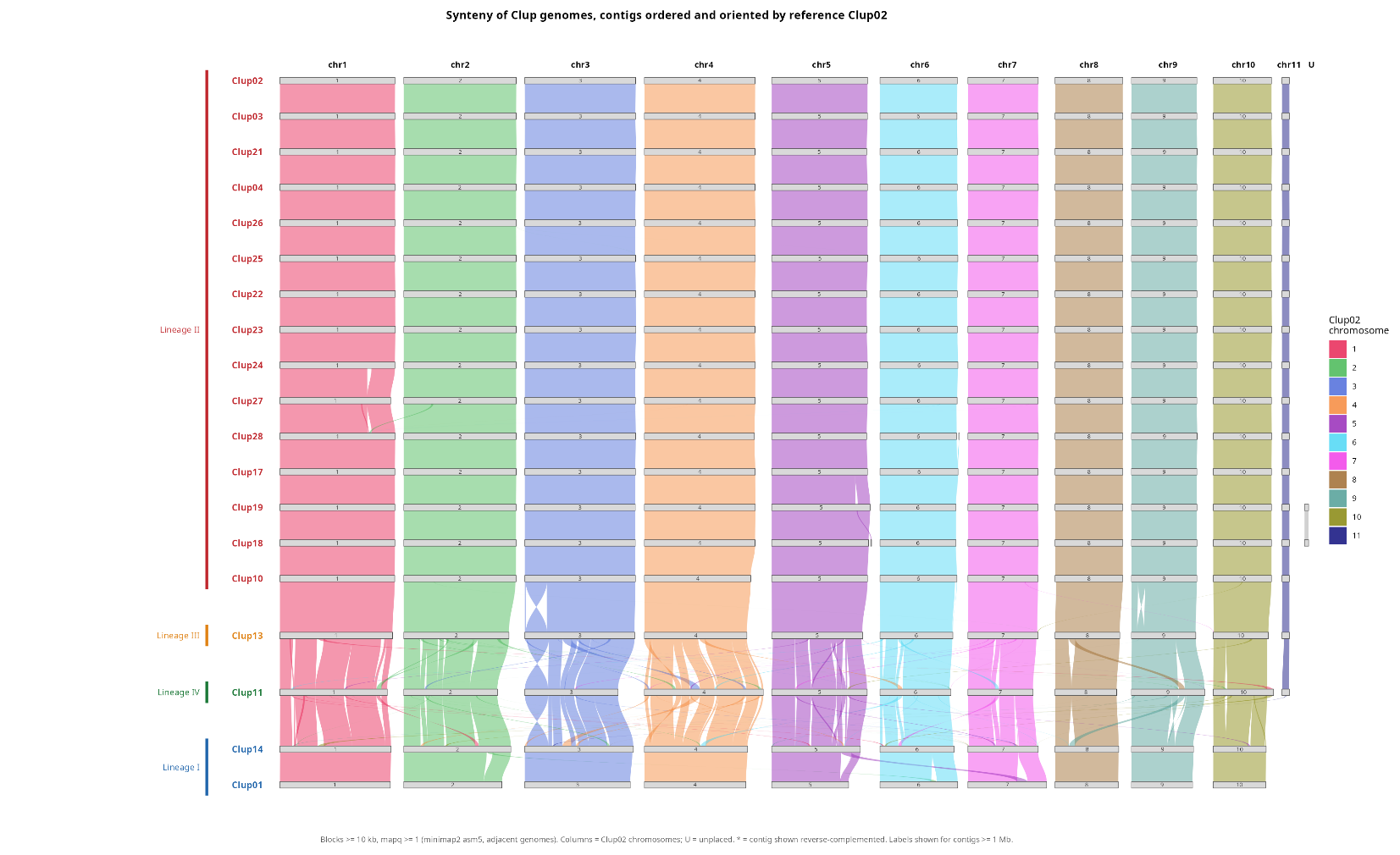
**Figure S8: *Colletotrichum lupini* synteny based on reference genome Clup02.** Lineage II shows high similarity but Clup18 and 19 contain an additional contig 12, which is likely part of chromosome 5 (see **Fig. S16**).

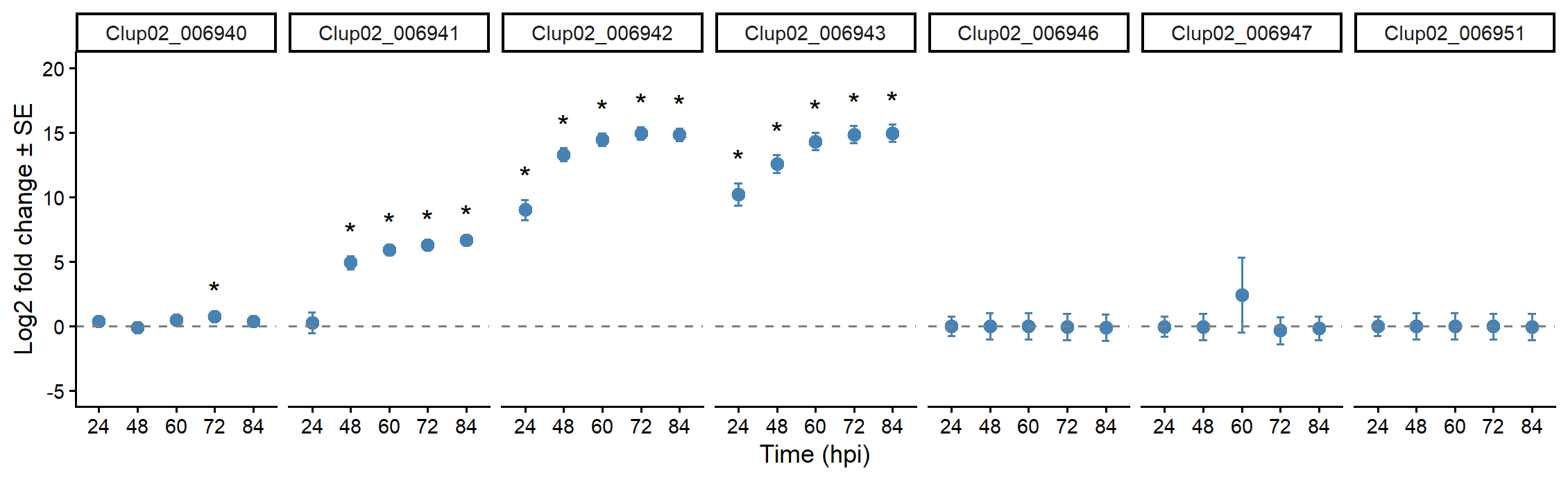

**Figure S9: Gene expression of accessory region found on chromosome 4 of Clup02 (AR4).** Differential expression compared to mycelium in culture of genes found on AR4 at 24, 48, 72 and 84 hours post inoculation (hpi). Showing three highly expressed genes encoding a necrosis-inducing protein (NPP1; Clup02_006943), a cyclic phosphodiesterase (Clup02_006942) and a NUDIX hydrolase (Clup02_006941). Asterisks indicate significant difference (t-test, * p < 0.05).

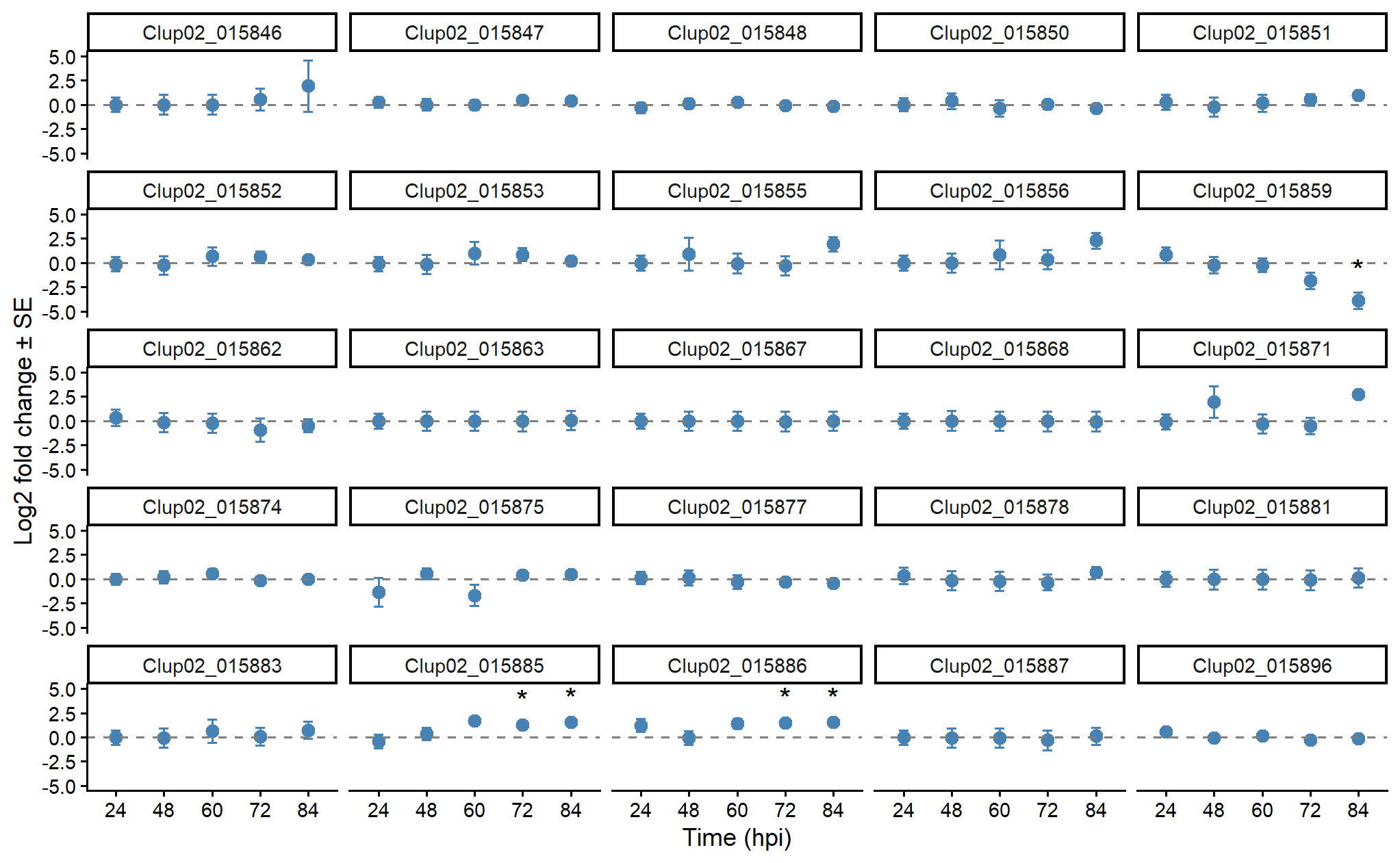
**Figure S10: Gene expression of accessory chromosome 11 (AC11) of Clup02.** No differential expression of genes found on AC11 at 24, 48, 72 and 84 hours post inoculation (hpi). Asterisks indicate significant difference (t-test, * p < 0.05).

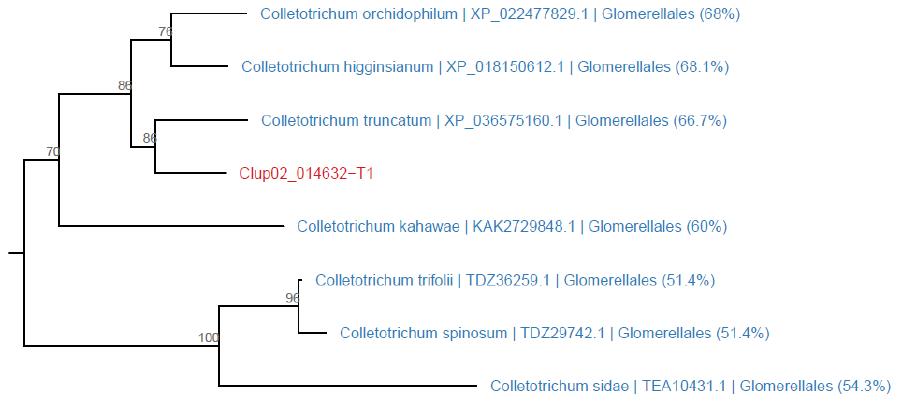

**Figure S11: Phylogenetic tree of homologs of Clup02_014632 found on *Starship* Ph04H01.** No homologs are found in closely related *Colletotrichum* species but only in species of the distant *truncatum*, *destructivum* and *gloeosporioides* complexes.

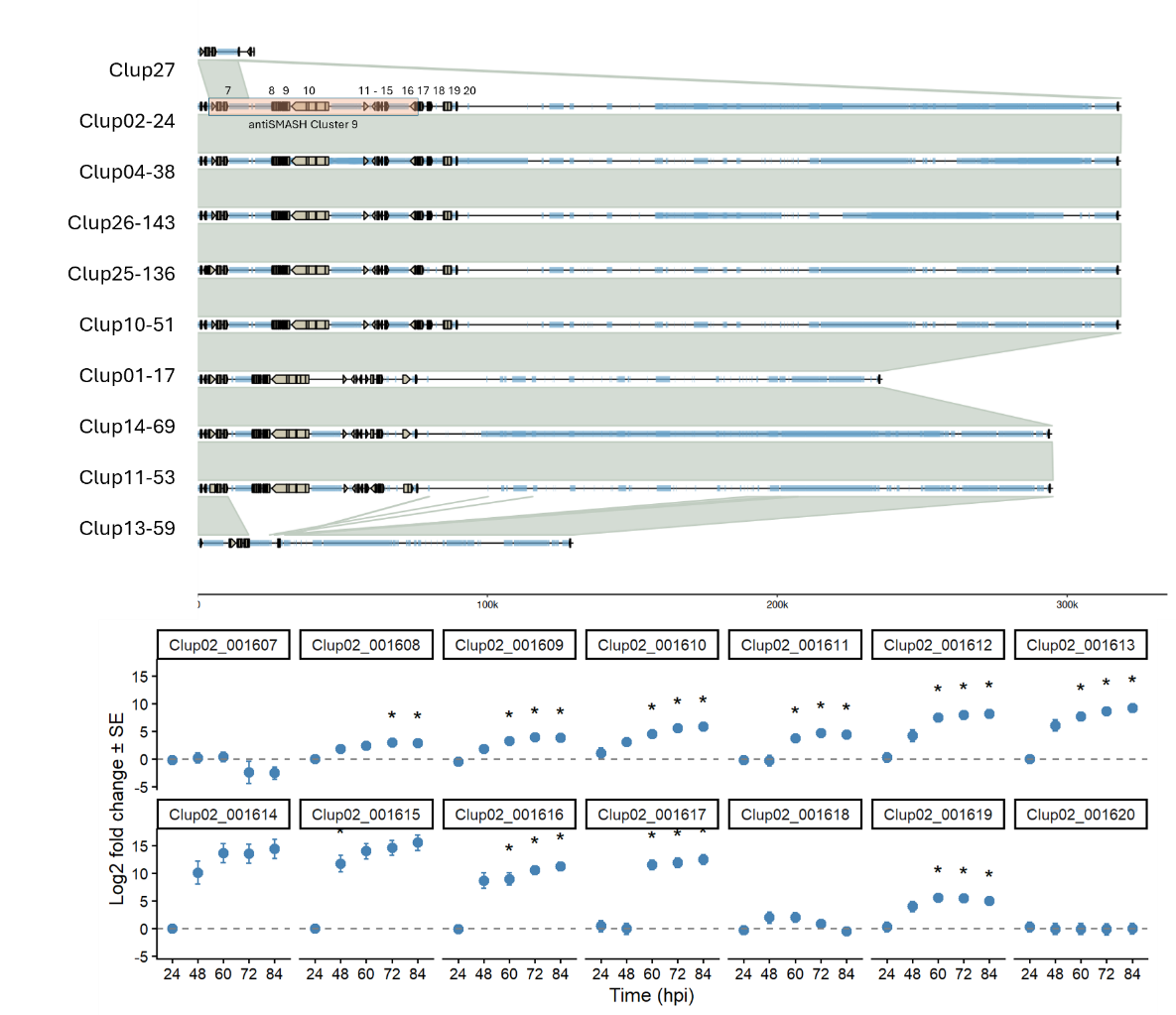

**Figure S12: Overview of Starship Ph1H03 located on chromosome 1 of Clup02. (a)** Alignment of Ph1H03 across *C. lupini*, with the metabolic cluster indicated in red on Clup02. **(b)** Expression of cargo genes, showing high expression of the metabolic cluster. Asterisks indicate significant difference (t-test, * p < 0.05).

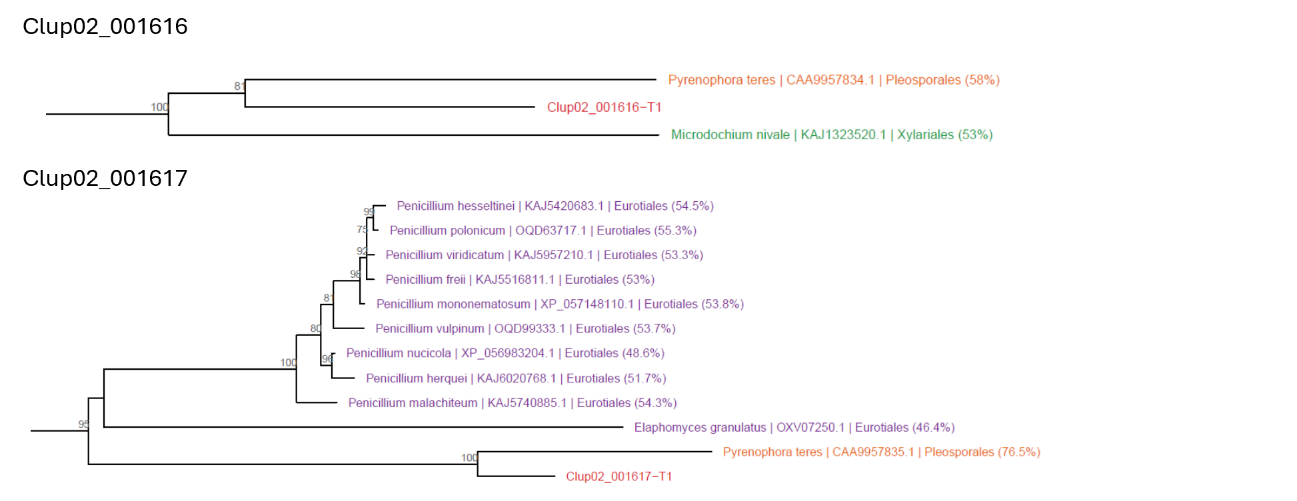

**Figure S13: Phylogenetic trees of *Starship* Ph01H03 cargo genes showing horizontal transfer.** Clup02_001616 has no homology within Colletotrichum but shows similarity with *Pyrenophora* and *Microdochium*, and Clup02_001617 shows similarity with *Pyrenophora*.

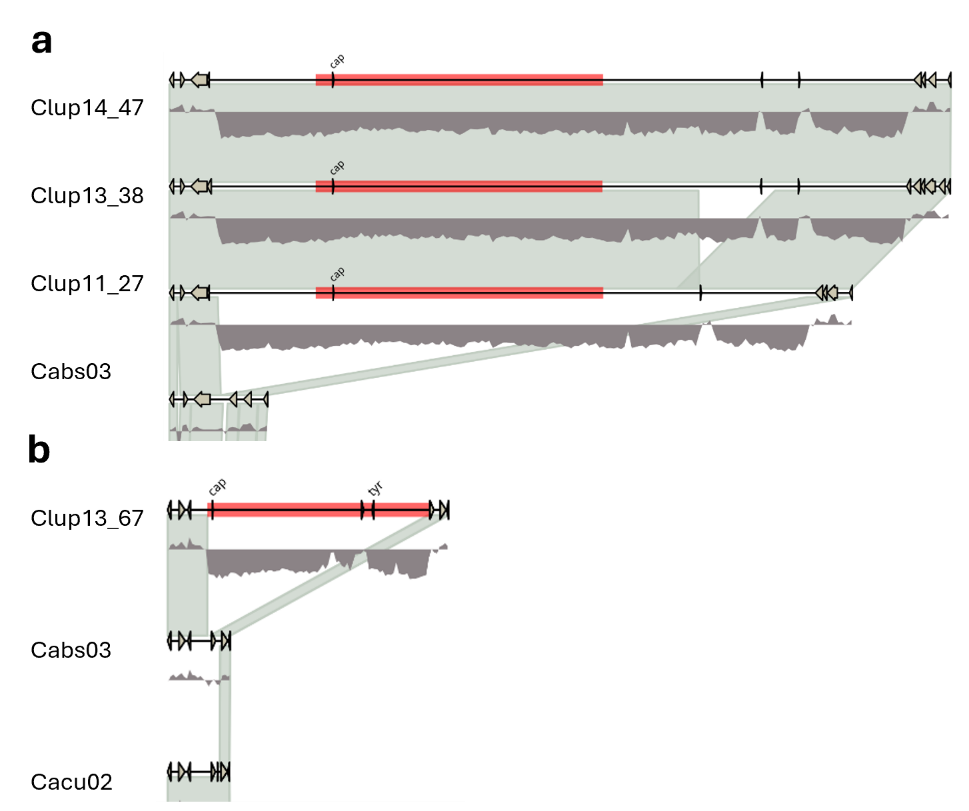

**Figure S14: Overview of *Starships* found in *Colletotrichum lupini*. (a)** Phoenix Starship located on chromosome 4 of Clup14 and absent in clonal lineage II. **(b)** *Galactica Starship* unique to lineage III.

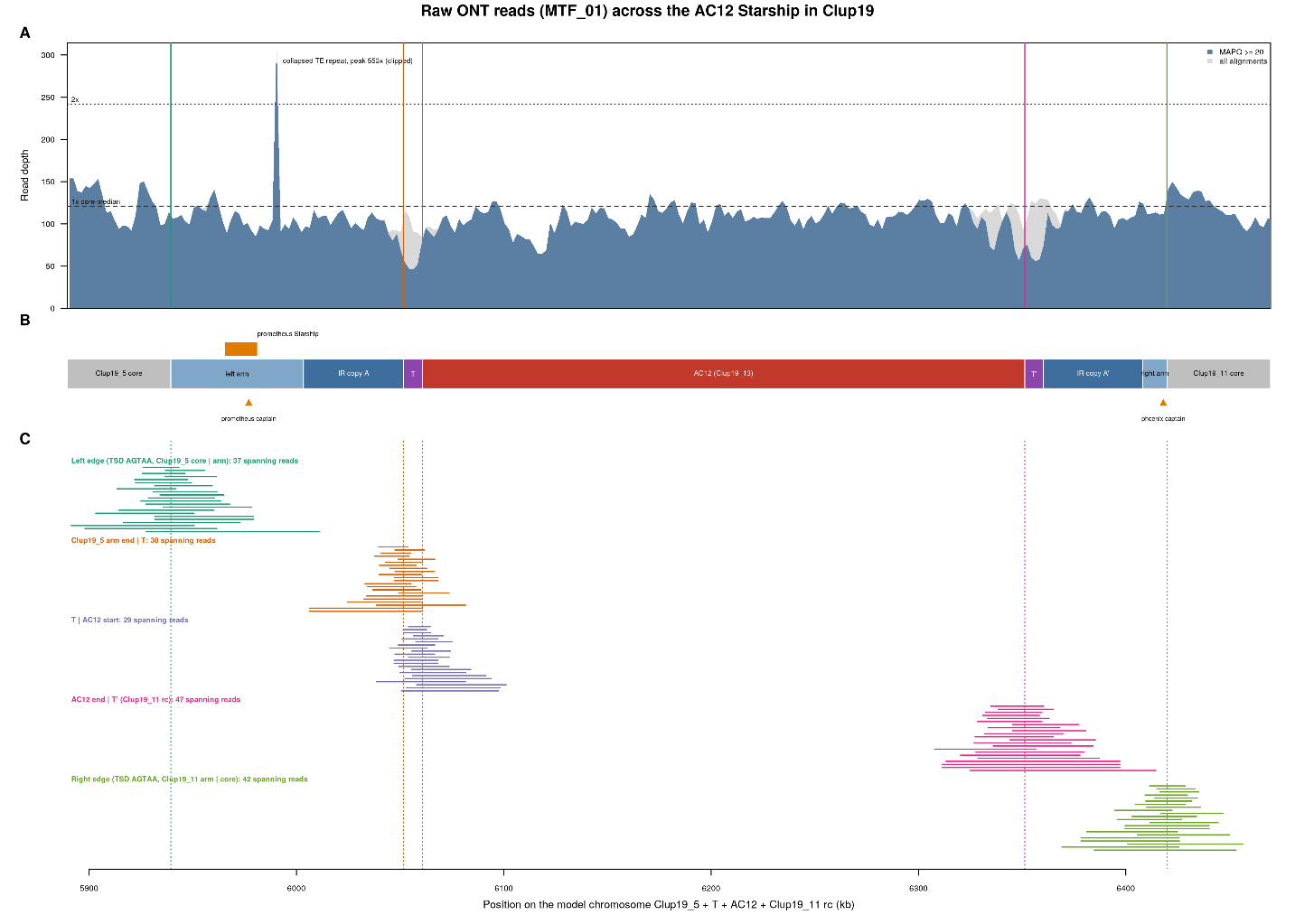

**Figure S15: Re-assembling chromosome 5 of Clup19. (a)** Read depth overview of contigs 5, 11 and 13. **(b)** Assembly overview of contigs 5, 13 and 11, with annotated *Prometheus Starship* element and insertion site (T) of AC12 (contig 13), flanking the contig and likely causing the misassembly. **(c)** Overview of overlapping raw Oxford Nanopore sequencing reads, showing overlap between contigs 5, 13 (AC12) and 11, suggesting they form one contig.

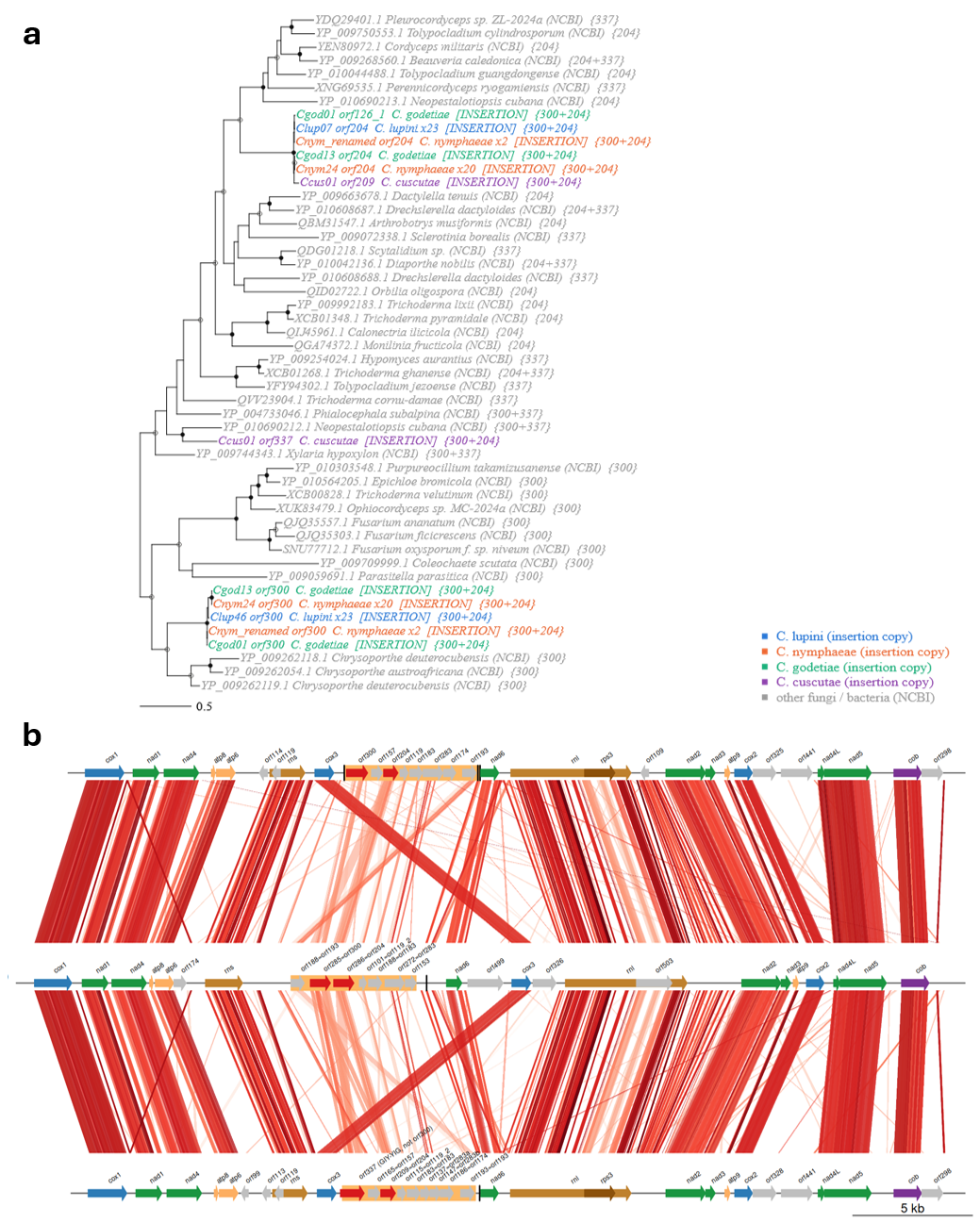

**Figure S16: Mobile element found in mitochondria of *C. lupini*, *C. godetiae*, *C. nymphaeae* and *C. cuscutae*. (a)** Phylogenetic tree of orf300 and orf204, located on mobile element, showing similarity with the crop pathogens *Neopestalotiopsis cubana* and *Chrysoporthe deuterocubensis.* **(b)** Synteny plot between mitochondria showing the mobile element in Clup02, *N. cubana* and Ccus01.
